# Hemi-fused blood-derived extracellular vesicles to deliver mRNA to the retina

**DOI:** 10.64898/2026.12.16.774516

**Authors:** Raffaella Daniele, Marijana Samardzija, Dina Otify, Oscar Boyadjian, Gabriele M. Woegenstein, Luca Merolla, Elvir Becirovic, Maryam Tabrizian, Christian Grimm, Elita Montanari

## Abstract

FDA-approved carriers delivering nucleic acids to the retina are limited. The primary strategy uses adeno-associated viruses to deliver DNA. However, this approach shows limited gene-packaging capacity, immunogenicity, and low compliance. On the other hand, synthetic lipid nanoparticles may elicit inflammatory responses. In this work, we developed a non-viral carrier based on human blood-derived extracellular vesicles (hb-EVs) for delivering exogenous RNAs (*e.g.*, mRNA) to retinal cells. Three classes of hb-EVs derived from red blood cells (rbc), plasma (pm), or platelets (pt) were investigated. hb-EVs were spontaneously hemi-fused with lipid nanovectors (LNVs) carrying mRNA, forming hemi-fused EVs (hfEVs) with an efficacy of over 85%. mRNA could be loaded into all three EV types with efficiencies exceeding 90%. All three hfEVs were non-toxic to ARPE-19 human retinal pigment epithelial cells but differed in uptake and transfection capacity, demonstrating natural tropism. pt-hfEVs showed the greatest uptake and reproducible transfection efficacy in ARPE-19, which appears to correlate with specific integrins and adhesion signaling on the pt-EV surface, as revealed by proteomics and uptake inhibitor studies. pt-hfEVs were selected and tested for their transduction efficiency of retinal cells in healthy mice following subretinal and intravitreal injections. pt-hfEVs carrying mCherry mRNA displayed a safe profile and primarily transfected retinal pigment epithelium (RPE) cells after subretinal administration, as well as some Müller glia and RPE cells after intravitreal administration. The outcome suggests that hybridizing appropriate EVs with LNVs creates a modular platform that enables retinal mRNA delivery for both administration routes. It allows for transfection of the deeper retinal cell layers, even *via* intravitreal injection, a rare feat that might open therapeutic opportunities for several untreatable genetic eye diseases.

## Introduction

Gene therapy is a transformative modality in medicine, characterized by its power, versatility, and precision (1,2). Despite the tremendous promise of genetic treatments, their effective delivery remains a major bottleneck (3). To date, only two classes of carriers have been approved by the FDA for the delivery of large nucleic acids (NAs): viral vectors (*e.g.*, adeno-associated viruses (AAVs))(4), primarily for DNA delivery as in Luxturna® (5), and synthetic lipid nanoparticles (LNPs) (6,7) mainly employed for messenger RNA (mRNA) delivery, including vaccine applications (8). However, these approaches face significant limitations. AAVs are constrained by limited gene packaging capacity (≤ 4.7 kbp), immunogenicity (9,10), potential genotoxicity (11), and low compliance (5,12). Despite the development of dual-AAV strategies to deliver split genes, they still face immunogenicity, suboptimal efficacy, and manufacturing complexity (13). Conversely, LNPs may elicit inflammatory responses, especially with repeated administration (14), and lack specific organ targeting (6,15). Over the past 25 years, extracellular vesicles (EVs) have emerged as promising alternatives to LNPs (16,17). EVs are naturally occurring, cell-derived vesicles usually divided into two classes based on biogenesis: exosomes (30-120 nm in diameter) and microvesicles (100-1000 nm in diameter) (18). They are ubiquitous in biological fluids, are released by nearly all cell types, and transport lipids, proteins, DNA, and RNA between cells and across organs (19–21). Their interesting biological properties have led to numerous studies and the creation of many companies to advance EV production and manufacturing and to investigate EVs as carriers for targeted delivery, particularly for RNAs. Nevertheless, efficient strategies for loading exogenous RNAs into natural EVs, especially large RNAs such as mRNAs, remain a major bottleneck (22–31). In addition to low RNA loading efficiency, cell manipulation to load EVs with RNA during secretion is associated with low reproducibility, limited efficiency, and increased complexity for large-scale EV production (32–34). Blood is a practical, scalable source of EVs, as are plasma and cellular fractions. In particular, erythrocyte and platelet concentrates can be obtained in large volumes through established blood-banking infrastructure (35–37). This abundant starting material allows isolation of EVs from plasma or *ex vivo* generation from pure blood-cell concentrates (38). In addition, human blood-derived EV (hb-EV) preparations can be obtained from a patient’s own blood for autologous use or from appropriately matched donor blood for allogeneic use (35). Plasma-derived EVs (pm-EVs) originate from a broad range of cell types and reflect the donor’s pathophysiological state through their heterogeneous composition, making them attractive diagnostic biomarkers and supporting their interactions with multiple tissues for systemic delivery (36,39–42). However, the overlap in size and density between EVs and circulating lipoproteins (e.g., HDL, LDL), which also dramatically outnumber EVs, complicates their isolation. Among cellular blood sources, erythrocytes and platelets are particularly attractive because they are abundant, anucleate, and routinely available as concentrated blood components, thereby minimizing the risk of undesirable EV-mediated horizontal gene transfer. Beyond their physiological roles in vascular homeostasis, coagulation, and immunomodulation, red blood cell-derived EVs (rbc-EVs) have a relatively simple, well-characterized composition. These features support their development as platforms for RNA delivery (35,43–46). Platelet-derived EVs (pt-EVs) were the earliest identified EVs and account for half of all EVs circulating in blood (47,48). Pt-EVs are released in large quantities upon platelet activation and comprise microvesicular and exosomal populations whose composition and function depend on the platelet agonist triggering their secretion (49–51). pt-EVs were initially determined to mirror platelet functions in hemostasis (52), vascular homeostasis (53), coagulation (54), and inflammation (55). While platelets cannot cross tissue barriers, their EVs can access the lymph, bone marrow, and synovial fluid, making them attractive drug-delivery systems (56). Interestingly, pt-EVs are also closely implicated in retinal pathophysiology, where they have been associated with retinal endothelial injury and blood-retinal barrier dysfunction in diabetic retinopathy. Drug-loaded pt-EVs have recently been shown to enhance delivery to retinal lesions and improve therapeutic efficacy in glaucoma models (57–60). This work aims to exploit the involvement of hb-EVs (65), particularly the pt-EVs’ capability to interact with retinal tissues, as a potential treatment modality for many genetic eye disorders affecting children and adults worldwide and leading to vision loss or blindness (61–63). To this end, the ability of rbc-EVs, pm-EVs, and pt-EVs to deliver mRNA to retinal cells was compared. We first generated mRNA-loaded hemi-fused functional EVs (hfEVs) using the hb-EVs, lipid nanovectors (LNVs), and mCherry mRNA. A hybrid platform could provide selective targeting *via* EVs while delivering mRNA *via* the synthetic LNV. The resulting formulations were assessed for size distribution, concentration, surface protein composition, morphology, hemi-fusion efficacy, and mRNA loading efficiency. Their ability to accumulate in and transfect human retinal pigment epithelium cells (ARPE-19) was then evaluated *in vitro*. The entry mechanisms of the lead hfEV formulations in ARPE-16 cells, as well as their protein and lipid profiles, were also determined. Finally, we investigated the distribution, transfection efficacy, and safety of the selected formulation in healthy mice following intravitreal and subretinal injections.

## Experimental Section

### Chemicals and Reagents

Sodium acetate trihydrate, sodium hydroxide, Dulbecco’s phosphate-buffered saline, ATTO-633-1,2-Dioleoyl-sn-glycero-3-phosphoethanolamine (DOPE), mPAGE® 4-12% Bis-Tris Precast Gel, mPAGE® 4X LDS Sample Buffer, DTT solution, Chlorpromazine HCl (CPZ), genistein, 5-(N-ethyl-N-isopropyl)amiloride (EIPA), methyl-β-cyclodextrin (MβCD), cytochalasin D, polysorbate 80, RGD peptide, Annexin V and Skim Milk Powder were purchased from Merck KGaA (Darmstadt, DE). DOPE was obtained from Avanti Polar Lipids (AL, USA). Quant-iT RiboGreen™ RNA Assay Kit, Slide-A-Lyzer™ MINI Dialysis Devices (20K MWCO), Fetal Bovine Serum, DMEM/F-12, UltraPure™ DNase/RNase-Free Distilled Water, Paraformaldehyde (4% in PBS), Ponceau S Staining Solution, PageRuler™ Plus Prestained Protein Ladder (10 to 250 kDa), Goat anti-Rabbit IgG (H+L) Secondary Antibody (HRP), CD63 Polyclonal Antibody (PA592370), CD9 Recombinant Rabbit Monoclonal Antibody (MA531980), TSG101 Polyclonal Antibody (28283-1-AP), Glycophorin A Polyclonal Antibody (15874-1-AP), SuperSignal™ West Pico PLUS Chemiluminescent Substrate, Micro BCA™ Protein Assay Kit were purchased from Thermo Fisher Scientific Inc. (MA, USA). Trans-Blo Turbo Mini PVDF Transfer Packs were obtained from Bio-Rad Laboratories (CA, USA). Lyophilized exosomes from plasma of healthy donors and Lyophilized exosomes from Human Platelets (thrombocytes) of healthy donors were purchased from HansaBioMed Life Sciences (Tallinn, EST). D-Lin-MC3-DMA, RIPA buffer, Protease Inhibitor Cocktail, and 10X Phosphate-buffered saline (PBS) were purchased from MedChemExpress (NJ, USA). ExoGlow™-Protein EV Labeling Kit (Green) was obtained from System Bioscience (CA, USA). mCherry mRNA and Cy5-mCherry mRNA were purchased from Cellerna Bioscience (Baesweiler, DE).

### Development and characterization of LNVs

mRNA-free LNVs were produced using a microfluidic device. A mixture of phospholipid, ionizable lipid, and non-ionic surfactant is added to ethanol and mixed in a chip with aqueous acetate buffer (pH 4), as reported in a previous publication, to form LNVs (64). The particle suspension was purified from ethanol by dialysis against sodium acetate (pH 4), then diluted in 10 mM PBS (pH 7.4). The hydrodynamic diameter (d_h_, nm) and polydispersity index (PDI) of LNVs were measured by dynamic light scattering (DLS) using a Malvern Zetasizer™ ZS instrument (Malvern Panalytical, UK), operating at a scattering angle of 179° and 25 °C. The particle concentrations and size distributions of LNVs were determined by nanoparticle tracking analysis (NTA) using a ZetaView™ PMX 130 instrument (Particle Metrix GmbH, Germany), featuring a 405-nm laser and a COMOS camera. The measurements were conducted at 25 °C, with sensitivity and shutter settings set to 85 and 120, respectively. Videos were recorded at 11 different positions, with two readings per position and a frame rate of 30/s. Samples were diluted in mQ to achieve at least 100 events per visual field, ensuring accurate measurements. Next, mRNA was mixed with pre-formed LNVs at pH 4 (N/P = 25 and 8), and the pH was raised to neutrality (pH 7.4) using 10X PBS to obtain mRNA/LNVs. The mRNA absorption/entrapment into LNVs was evaluated with the RiboGreen assay. Three independent batches of all formulations were tested (n = 3).

### Isolation of rbc-EVs

rbc-EVs were isolated as previously described (65). Leukocyte-depleted whole-blood units from O+ human donors were purchased from ZenBio and anticoagulated with sodium heparin. Upon receipt, packed rbc were diluted in cold PBS and washed three times at 4°C at 1,000 × g for 8 minutes. Cells were resuspended in PBS-SAGM to a hematocrit of 40%. Calcium chloride was added to a final concentration of 1 mM, and calcium ionophore A23187 to 10 µM. The suspension was incubated for 16 hours at 37 °C with 5% CO₂. Live and dead rbc were removed by sequential centrifugation at 600 × g for 20 minutes and 2,000 × g for 25 minutes. Supernatants were transferred into SW32Ti tubes and centrifuged at 10,000 × g for 30 minutes at 4°C to pellet large vesicles and debris. rbc-EVs were then pelleted by ultracentrifugation at 100,000 × g for 80 minutes at 4°C. Pellets were resuspended in 0.2 µm–filtered PBS and overlaid on a 60% (w/v) sucrose cushion, followed by ultracentrifugation at 75,000 × g for 16 hours at 4°C. The red, rbc-EV-containing layer was collected, diluted in filtered PBS, and washed at 100,000 × g for 80 minutes at 4°C. Pellets were resuspended in filtered PBS containing 4% trehalose and stored at – 80 °C until use. Before use, rbc-EVs were thawed and pelleted at 15,000 × g for 30 minutes, and resuspended in filtered PBS to remove trehalose.

### Physicochemical and biological characterization of rbc-EVs, pm-EVs and pt-EVs

EVs were characterized for size distribution and particle concentration using NTA. Total protein content was analyzed by BCA assay using the Micro BCA Kit. EVs were lysed in RIPA buffer, and lysates were analyzed according to the manufacturer’s instructions. Absorbance measurements were conducted using a Tecan Infinite™ 200Pro plate reader at 562 nm. A bovine serum albumin (BSA) calibration curve ranging from 2 to 40 µg/mL was used to determine absolute protein concentration. Western blotting was used to investigate the EV surface proteins CD9 and CD63 and the intraluminal protein TSG101. EVs were lysed on ice using RIPA buffer containing protease inhibitors. After 15 minutes of incubation, lysates were centrifuged at 14,000 g at 4 °C, and supernatants were mixed with 4X LDS sample buffer, with or without 1 mM DTT. Samples were incubated at 75 °C for 10 minutes with mild shaking. Then, samples were centrifuged, and supernatants were loaded onto a 4-12% Bis-Tris precast polyacrylamide gel and run for 35 minutes at 200 V in MOPS buffer. Proteins were transferred to a PVDF membrane using a Trans-Blot Turbo apparatus from Bio-Rad Laboratories, operated at 1.5 A for 7 minutes. Membranes were blocked with 5% skimmed milk in TBST, and then incubated overnight at 4 °C with primary antibodies diluted in 5% skimmed milk in TBST. The day after, membranes were extensively washed with TBST and incubated for 1 hour at RT with the secondary antibody diluted in 5% skimmed milk in TBST. Finally, the membranes were washed and incubated with the chemiluminescent reagent for 15 minutes before imaging. Pictures were acquired on a ChemiDoc MP System (Bio-Rad) using the automatic exposure modality. EV morphology was investigated by cryo-transmission electron microscopy (cryo-TEM). 3 µL of EV samples in PBS were added to glow-discharged (30 s in an Emitech™ K100X glow discharge system, Quorum Technologies Ltd., UK) 300-mesh lacey carbon-coated copper grids. A Vitrobot™ Mark II (Thermo Fisher Scientific, USA) was used to vitrify the samples in a liquid ethane-propane mixture. Sample excess was removed by controlled blotting, and the grids were then transferred to a Gatan™ cryo-holder and imaged with a Tecnai™ F20 Cryo microscope (Field Electron and Ion Company, USA) operated at 200 kV in bright-field mode and maintained at −180 °C during observation. Micrographs were recorded under low-dose conditions (<500 electrons/nm^2^) using a Falcon II™ 4K Direct Electron Detector (Field Electron and Ion Company, USA).

### hfEV formation: hemi-fusion of LNVs with rbc-EVs, pm-EVs, and pt-EVs

mRNA/LNVs were first diluted with PBS to reach the same particle concentration as the EVs and then mixed with 10 µL rbc-EVs (conc. ∼ 7×10^12 particles/mL), or 10 µL pm-EVs (conc. ∼ 6×10^11 particles/mL), or 10 µL pt-EVs (conc. ∼ 2.5×10^11 particles/mL). To assess hfEV formation, EVs were labeled with the ExoGlow™ Protein – EV labeling kit according to the manufacturer’s instructions with some modifications. Briefly, 10 µL EVs were diluted with 40 µL sterile PBS, mixed with the dye, and incubated for 20 minutes at 37 °C. Next, 16.7 µL ExoQuick™ TC was added to the EVs, and the mixture was incubated overnight at 4 °C. Green-labeled EVs were washed by centrifugation at 14,000 g for 10 minutes at 4 °C and finally resuspended in 10 µL sterile PBS. Fluorescently labeled LNVs (ATTO-633-DOPE) and EVs (ExoGlow™ Protein - Green) were then mixed at a particle ratio of 1:1. Samples were incubated for 30 minutes at 37 °C under mild agitation (300 rpm), and hfEV formation was assessed using a Flow NanoAnalyzer™ N30 instrument (NanoFCM Co., Ltd., Nottingham, UK). The hfEV population was defined as the percentage of double-positive events. Events were recorded for 1 minute on three channels (488/10, 525/40, and 670/30) using bandpass filters and collected with a single-photon counting avalanche photodiode detector (SPCM APD). For labeled EVs, the blue 488 nm laser was set to 10/50 mW; for ATTO-633-DOPE, the red 638 nm laser was set to 40/100 mW, with an SS decay of 0.2%. Samples were processed using the NanoFCM™ Professional Suite software (version 1.8, NanoFCM Co., Ltd., UK), and the data were analyzed with the FlowJo™ v10 software (BD Biosciences, USA). Three independent batches of all formulations were tested (n = 3). The presence of EV markers after the hemi-fusion process and the morphology of the hfEVs were confirmed using Western blotting and cryo-TEM, respectively.

### Evaluation of the mRNA loading into rbc-hfEVs, pm-hfEVs and pt-hfEVs

Pre-formed LNVs were loaded with Cy5-mRNA (N/P ratio 25) and analyzed using the Flow NanoAnalyzer after dilution in 10 mM PBS at pH 7.4. LNVs associated with Cy5-mRNA were then mixed with labeled rbc-EVs, pm-EVs, or pt-EVs at a 1:1 particle ratio. Suspensions were incubated at 37 °C for 30 minutes. mRNA loading into hfEVs was indicated as the percentage of the double-positive population. Events were recorded for 1 minute on three channels (488/10, 525/40, and 670/30) using bandpass filters and collected with a single-photon counting avalanche photodiode detector (SPCM APD). For labeled EV detection, the blue 488 nm laser was set to 10/50 mW, whereas for Cy5-mRNA, the red 638 nm laser was set to 40/100 mW with an SS decay of 0.2 %. The samples were processed using the NanoFCM™ Professional Suite software (version 1.8, NanoFCM Co., Ltd., UK) and the data were analyzed with the FlowJo™ v10 software (BD Biosciences, USA). Three independent batches of all formulations were tested (n = 3).

### Cell culture conditions

ARPE-19 cells were cultured under tissue growth conditions in DMEM/F12, supplemented with 10% FBS, 1% penicillin/streptomycin (P/S), and Glutamax™ (66). The subculturing ratio ranged from 1:3 to 1:6, depending on the experimental requirements. Cells were used between passages 25 and 32. Once the cells reached confluence, they were harvested with 0.25% trypsin and seeded onto plates for further testing.

### ARPE-19 cell viability

Cell viability was determined using the CellTiter 96® AQueous One Solution Cell Proliferation Assay (MTS) (Promega, Switzerland). ARPE-19 cells (2,500 cells per well in 200 µL of supplemented DMEM/F12) were seeded in a 96-well plate and incubated for 24 hours at 37 °C. Two µL of mRNA-associated LNVs or hfEVs at specific final lipid concentrations (ranging from 12.5 to 200 ng/well, df = 1:2) were then added to the wells and incubated with the cells for 24 hours. As a negative control, cells received 2 µL PBS. Cells received 0.5% (v/v) Triton™ X-100 as a positive control. Then, the medium was removed, cells were gently washed with PBS, and 100 µL of complete DMEM was added. Twenty µL of MTS reagent was added, and ARPE-19 cells were incubated for 1 hour at 37 °C. Absorbance was recorded at 490 nm using a Tecan Spark™ and an Infinite™ M200 plate reader (both Tecan, Switzerland). Results were processed using i-control™ 2.0 Software. Three independent batches of all formulations were tested (n = 3).

### Uptake of rbc-hfEVs, pm-hfEVs, or pt-hfEVs in ARPE-19 cells

50,000 ARPE-19 cells were seeded per well in a 24-well plate one day before the experiment. After 24 hours of incubation at 37 °C and 5% CO_2_, cells were incubated with 2×10^9 particles/well of fluorescent LNVs or fluorescent hfEVs, diluted in cell culture medium supplemented with 0%, 10%, or 90% FBS. After 4 hours, cells were washed once with DMEM/F12 supplemented with 10% FBS, then twice with DPBS, and finally harvested by trypsinization. Cells were fixed with 1% paraformaldehyde (PFA) and analyzed for ATTO-633 fluorescence by flow cytometry using a BD LSR Fortessa SORP (St. Jose, USA). The instrument was equipped with 4 lasers and 18 measurable parameters (2 light-scatter signals and 16 fluorescent signals). Three independent batches of all formulations were tested (n = 3).

### mCherry-mRNA expression in ARPE-19 cells

10,000 ARPE-19 cells were seeded per well in a 96-well plate one day before transfection. After 24 hours of incubation with mCherry mRNA-loaded LNVs, rbc-hfEVs, pm-hfEVs, or pt-hfEVs at 37 °C and 5% CO_2_, the culture medium was replaced with 80 µL of fresh medium containing 0, 10, or 90% FBS and 20 µL of treatment. As a negative control, cells treated with PBS were investigated. For each condition, a final mRNA dose of 50 ng per well was added to the cells, and the final serum concentration was ∼ 0%, 10%, or 90% (v/v). The cells were then washed twice with DPBS, harvested by trypsinization, and mCherry expression was assayed by flow cytometry using a BD LSR Fortessa SORP (St. Jose, USA). Data were analyzed with the FlowJo™ v10 software (BD Biosciences, USA). Three independent batches of all formulations were tested (n = 3).

### Lipidomic analysis of pt-EVs *vs.* rbc-EVs

Untargeted lipidomics analysis was performed as previously described with some modifications (67). Lipid extraction was performed using the butanol: methanol (BuMeE, 1:1, v/v) method prior to LC-MS/MS analysis. A total of 100 uL BuME + 5 mM ammonium formate was added, including the internal standard mixture EquiSPLASH (Avanti Polar Lipids, 1 μg/sample). Samples were vortexed and briefly sonicated before shaking for 20 minutes in a thermomixer at RT and 1,000 rpm. Afterward, samples were centrifuged at RT for 10 minutes at 16,000 rcf. The supernatant was transferred to a new tube and dried at RT under a gentle nitrogen stream, and the remaining tube was used for proteomics analysis. The dried samples were then reconstituted in 300 uL of MeOH:IPA (1:1, v/v), vortexed, and shaken in a thermomixer at RT for 10 minutes at 1,000 rpm. Finally, samples were centrifuged at RT for 10 minutes at 16,000 rcf before transferring the supernatant to an LC-MS glass vial. Analyses were conducted on a Thermo Vanquish Horizon Binary Pump UHPLC system coupled to a Thermo Orbitrap Exploris 240 mass spectrometer with a heated electrospray ionization (HESI) source. Chromatographic separation was achieved on a Waters ACQUITY Premier BEH C18 column (1.7 µm, 2.1 × 50 mm) maintained at 60 °C. Mobile phase A was MeCN:H_2_O (60:40, v/v) with 5 mM ammonium acetate, and mobile phase B was MeCN:IPA (10:90, v/v) with 5 mM ammonium acetate. The following gradient was applied at 0.6 mL/min: 0 min, 15% B; 1.87 min, 30% B; 2.08 min, 48% B; 9.17 min, 82% B; 9.59 min, 99% B; 10.08–12.6 min, 99% B; followed by re-equilibration to 15% B. The injection volume was 3 µL. The Orbitrap Exploris 240 was operated in positive ionization mode with the following source settings: sheath gas = 30, auxiliary gas = 13, spray voltage = 3,800 V, vaporizer temperature = 350 °C, ion transfer tube temperature = 300 °C. Internal mass calibration was performed at the start of each run, and mild trapping was enabled to minimize in-source fragmentation. MS1 settings: resolution 60,000; scan range 150–2000 m/z; AGC target 1e6; maximum injection time 10 ms. MS2 settings: DDA of top five precursors, isolation window 1 m/z; stepped normalized collision energy 10, 30, and 40%; resolution 30,000; AGC target 1e5; maximum injection time 10 ms; RF lens 50%. Quality control was performed using a pooled QC of all samples at the beginning, middle, and end of the batch. Lipids were identified using Compound Discoverer 3.3.3.200, and curated data were PQN-normalized. Differential expression testing was selected automatically based on Shapiro–Wilk normality and sample size (Welch’s t-test for n ≥ 6/group; limma for n < 6/group; Wilcoxon for non-normal), with Benjamini–Hochberg correction to control FDR (adjusted p < 0.05) (68). A fold-change threshold of |log₂FC| > 0.585 (1.5-fold) was applied, with a stricter |log₂FC| > 1 for the top 50 lipid features shown as row-wise z-scored log₂ intensities. Effect sizes were computed as Cohen’s d (negligible < 0.2; small 0.2–0.5; medium 0.5–0.8; large > 0.8). Lipid class enrichment was assessed by log₂ odds ratio (Benjamini–Hochberg adjusted p < 0.05), showing enrichment of PE, SM, PS, and CAR, and depletion of LPC, LPE, PC, and PI in ptEVs. Statistical analysis and data visualization were performed in R (version 4.6.1; R Core Team, 2026) (69) within the RStudio IDE (version 2026.09.0+174; Posit Software, PBC) (70), using the limma package for differential expression testing and custom scripts for PQN normalization and lipid class enrichment analysis.

### Proteomics analysis of pt-EVs *vs.* rbc-EVs

After lipid extraction, EV samples were lyophilized and resuspended in 100 µl of RIPA lysis buffer. The samples were mechanically lysed using a tissue homogenizer (TissueLyser II, QUIAGEN) with 2x2min cycles at 30 Hz, followed by boiling at 95°C for 10 minutes while shaking at 800 rpm on a Thermoshaker (Eppendorf). The complete samples were collected, reduced with 5 mM TCEP (tris(2-carboxyethyl)phosphine), and alkylated with 15 mM chloroacetamide at 30°C for 30 minutes. Samples were processed using single-pot solid-phase enhanced sample preparation (SP3). The SP3 protein purification, digestion, and peptide clean-up were performed using a King Fisher Flex System (Thermo Fisher Scientific) and Carboxylate-Modified Magnetic Particles (GE Life Sciences; GE65152105050250, GE45152105050250) (71,72). Beads were conditioned according to the manufacturer’s instructions, consisting of 3 washes with water at 1 µg/µl. Samples were diluted with 100% ethanol to a final concentration of 60% ethanol. The beads, wash solutions, and samples were loaded into 96-well plates or microplates and transferred to the KingFisher. The following steps were carried out on the robot: collection of beads from the last wash, protein binding to beads, washing of beads in wash solutions 1-3 (80% ethanol), protein digestion (overnight at 37°C with 500 ng RapiZyme Trypsin (Waters) 50 mM Triethylammonium bicarbonate (TEAB)), and peptide elution from the magnetic beads using Milli-Q water. The digest solution and water elution were combined, dried to completion, and re-solubilized in 20 µL of MS sample buffer (3% acetonitrile, 0.1% formic acid). Half of the samples were loaded onto Evotips (Evosep Biosystems), according to the manufacturer’s instructions. LC-MS/MS analysis was performed on an Orbitrap Astral (Thermo Scientific) equipped with an EASY ion source (Thermo Fisher Scientific) and coupled to an Evosep One (EvoSep Biosystems). Samples were separated with the Evosep Whisper Zoom method ‘’40 samples/day’’ keeping the analytical column (Aurora Elite column 15 cm, 75 µm ID, 1.7 µm C18, IonOpticks) at 50 °C. Solvent A was 0.1% formic acid, and solvent B was 0.1% formic acid in 99.9% acetonitrile. The mass spectrometer was operated in data-independent acquisition (DIA) mode. DIA scans covered an m/z range of 380–980 using 2 m/z isolation windows in the Astral mass analyzer. For the DIA scans, the automatic gain control (AGC) target was set to 3×10^4, with a maximum injection time of 3 ms and a fixed normalized collision energy (NCE) of 25%. Each duty cycle was completed with a full MS scan acquired over an m/z range of 380–980 at a resolution of 240,000, with an AGC target of 5×10^6 and a maximum injection time of 5 ms. The acquired MS data were processed for identification and quantification using DIANN version 2.3.2. (73). Spectra were searched using the UniProt human database (UP000005640, Taxonomy 9606, 1 sequence per gene) in FASTA format and common protein contaminants. Carbamidomethylation of cysteine was fixed, while methionine oxidation was variable. Enzyme specificity was set to trypsin/P, allowing a minimal peptide length of 7 amino acids and a maximum of two missed cleavages. Differential abundance was assessed by a moderated t-test with Benjamini–Hochberg correction (adjusted p < 0.05, log₂FC > 1). EV markers and integrin-associated proteins were compared using two-way ANOVA with Dunnett’s test. Functional enrichment of the top 50 differentially abundant proteins was performed using STRING GO enrichment (biological process and pathway terms), with FDR < 0.05 (Benjamini–Hochberg); enriched terms included protein targeting, vesicle-mediated transport, cell adhesion regulation, extracellular matrix organization, and integrin-mediated signaling. Downstream statistical analysis and visualization were performed using R (version 4.6.1; R Core Team, 2026) (69) within the RStudio IDE (version 2026.09.0+174; Posit Software, PBC) (70), using the limma package for moderated t-tests and clustering. Profiler package was used for functional enrichment, with STRING for GO and pathway enrichment analysis.

### Uptake inhibitor study of pt-hfEVs

For pt-hfEVs, an uptake inhibitor investigation in ARPE-19 cells was conducted. First, cell viability was assessed by an MTS assay, as described above, after adding the inhibitors listed below. Next, 20,000 ARPE-19 cells were seeded per well in a 96-well plate one day before the experiment. After 24 hours of incubation at 37 °C and 5% CO_2_, the cell medium was replaced with fresh medium, and cells were pre-incubated with 15 µM CPZ, 200 µM genistein, 40 µM EIPA, 5 mM MβCD,5 µM Cytochalasin D, 1 mM RGD peptide or 100 µg/mL Annexin V. After 30 minutes, 5×10^9 particles/well of fluorescent ATTO-633-LNVs or fluorescent ATTO-633-pt-hfEVs were added to each well. After 1 hour, cells were washed once with DMEM/F12 supplemented with 10% FBS, then twice with DPBS, and finally harvested by trypsinization. Cells were fixed with 1% PFA and analyzed for ATTO-633 fluorescence by flow cytometry using BD LSR Fortessa SORP (St. Jose, USA) (n = 3).

### Subretinal and intravitreal injections of mRNA/pt-hfEVs in healthy mice

All experimental procedures were performed according to ‘The Association for Research in Vision and Ophthalmology’ statement on animal use in ophthalmic and vision research and the regulation of the veterinary authorities of Canton Zurich, Switzerland (license numbers: ZH105_2022 and ZH069/25). Wild-type (C57BL6/J) mice were maintained at the Laboratory Animal Service Center (LASC), University of Zürich, under a 14/10-hour light-dark cycle, with an average light intensity of 60-150 lux at the cage level, and had ad libitum access to food and water. Nine- to 12-week-old mice were euthanized using CO_2_ followed by decapitation or cervical dislocation. Subretinal (SR) or intravitreal (IV) injections were performed as described by Ebner *et al.* (74). Pupils were dilated with 1% Cyclogyl (Alcon Pharmaceuticals, Fribourg, Switzerland) and 5% Neosynephrin (Ursapharm Schweiz GmbH, Hünenberg). Mice were anesthetized with a subcutaneous injection of ketamine (85 mg/kg, Parke-Davis, Berlin, Germany)/xylazine (10 mg/kg, Bayer AG, Leverkusen, Germany) and placed on a heating pad at 37°C. The temporal sclera was punctured just beneath the ora serrata for intravitreal or transvitreal subretinal delivery of 1 µl PBS as a negative control, mRNA/LNVs, and mRNA/pt-hfEVs, at the particle concentration of 1×10^11 particles/mL with 8 µg/mL loaded mRNA. The administered mRNA dose was 8 ng/eye in 1 × 10^8 particles. Each treatment group, including the control group, comprised two bilaterally treated mice (n = 4 eyes).

### Immunostaining of the mouse retina

5 days after injections, dorsally marked eyes were fixed in 4% PFA and processed for cryosectioning (75). Naso-temporal, 12-µm-thick sections were immunolabelled with anti-mCherry (M11217, Invitrogen, Thermo Fisher Scientific) and anti-IBA1 (also known as Allograft Inflammatory Factor 1, 019-19741, Wako, Neuss, Germany) antibodies. After incubation with appropriate secondary antibodies, images were acquired using a fluorescence microscope (AxioImager Z2, Carl Zeiss AG, Feldbach, Switzerland).

### Statistical analysis

For EV characterization and *in vitro* experiments, a sample size of n = 3 was used, corresponding to 3 independent experiments. The displayed values are the group means, and the error bars indicate the standard deviation inferred from these 3 replicates. In all bar charts, the displayed values correspond to the means of their groups. Error bars indicate the standard error of the mean inferred from these 3 replicates, and individual data points are displayed. Significance was determined as follows: for statistical comparisons between samples and across groups, two-way ANOVAs were used, followed by Tukey’s post hoc test. Statistical tests and data analysis were performed on PRISM 11.0. Results were deemed significant if p<0.05. The following notation conventions were adopted: * p<0.05, ** p<0.01, *** p<0.001, **** p<0.0001.

## Results and discussion

### Development of an effective strategy for loading EVs with mRNAs and characterization of the EV-loaded platforms

To entrap substantial amounts of mRNA in EVs, we improved a strategy we developed a few years ago, which achieved RNA loading efficiencies of up to ∼40% for short interfering RNAs (siRNAs) and mRNAs into mesenchymal stem cell-derived EVs (64). We produced lipid nanovectors (LNVs) using specific lipids (HemiFect™) that enable near-complete 1-to-1 particle hemi-fusion with EVs, yielding an mRNA loading efficiency (LE) of up to ∼ 90% in hemi-fused extracellular vesicles (hfEVs). Unlike in our previous work (64), LNVs were first produced using a microfluidic device, and the mCherry mRNA was subsequently mixed with preformed LNVs at acidic pH (pH = 4). mRNA/LNVs were then mixed with EVs at neutral pH for 30 minutes at a 1:1 particle ratio, spontaneously forming mRNA/hfEVs (**Figure 1A**). EVs from red blood cells (rbc-EVs), plasma (pm-EVs), and platelets (pt-EVs) were investigated. **Figures 1B** and **C** show that all hfEVs exhibited a single population with an average size of around 150 nm, as measured by DLS and NTA, respectively. The size-by-number parameter was chosen because it was more consistent with NTA data, but the zeta-average results are also reported in the SI (**Figure 2SI**). Different isolation and purification methods yielded different EV concentrations (particles/mL), with rbc-EVs showing the highest and pt-EVs the lowest (**Figure 1D**). We observed that EV concentration affects its fusion rate with LNVs and that it should be at least 10^9 particles/mL to achieve substantial particle fusion and mRNA loading. The mRNA loading into LNVs and all hfEVs was greater than 90%, as measured by the RiboGreen assay (**Figure 1SI**). Western blotting confirmed the presence of two representative markers in the EVs and related hfEVs: pm-EVs and pt-EVs were positive for the tetraspanin CD9 (membrane protein), whereas rbc-EVs displayed only TSG101 (intraluminal protein) (76). These EV markers were also detected after hemi-fusion with mRNA/LNVs (**Figure 1E**), confirming structural retention of these proteins, as previously demonstrated in our work (64). The morphology of hfEVs was investigated with cryo-TEM. Images show successful hemi-fusion between mRNA/LNVs and rbc-EVs, pm-EVs, or pt-EVs (**Figures 1F-1M**). Importantly, after hemi-fusion with mRNA/LNVs, most of the EV surface remains exposed to the solvent, allowing for exploitation of EVs’ natural targeting capabilities. After interacting with mRNA, as shown by cryo-TEM images, LNVs appear to switch from a partially lamellar to a fully non-lamellar nanoarchitecture (**Figures 1F** and **1G),** which is important for successful fusion with the EV bilayer (64). Furthermore, one mRNA/LNV particle hemi-fuses with one EV, resulting in well-structured mRNA/hfEVs as shown in **Figures 1I, 1K**, and **1M**. Cryo-TEM images indicate that almost all EVs are hemi-fused with mRNA/LNVs. Further images of all mRNA/hfEVs are presented in **Figure 3SI**.

**Figure 1.**
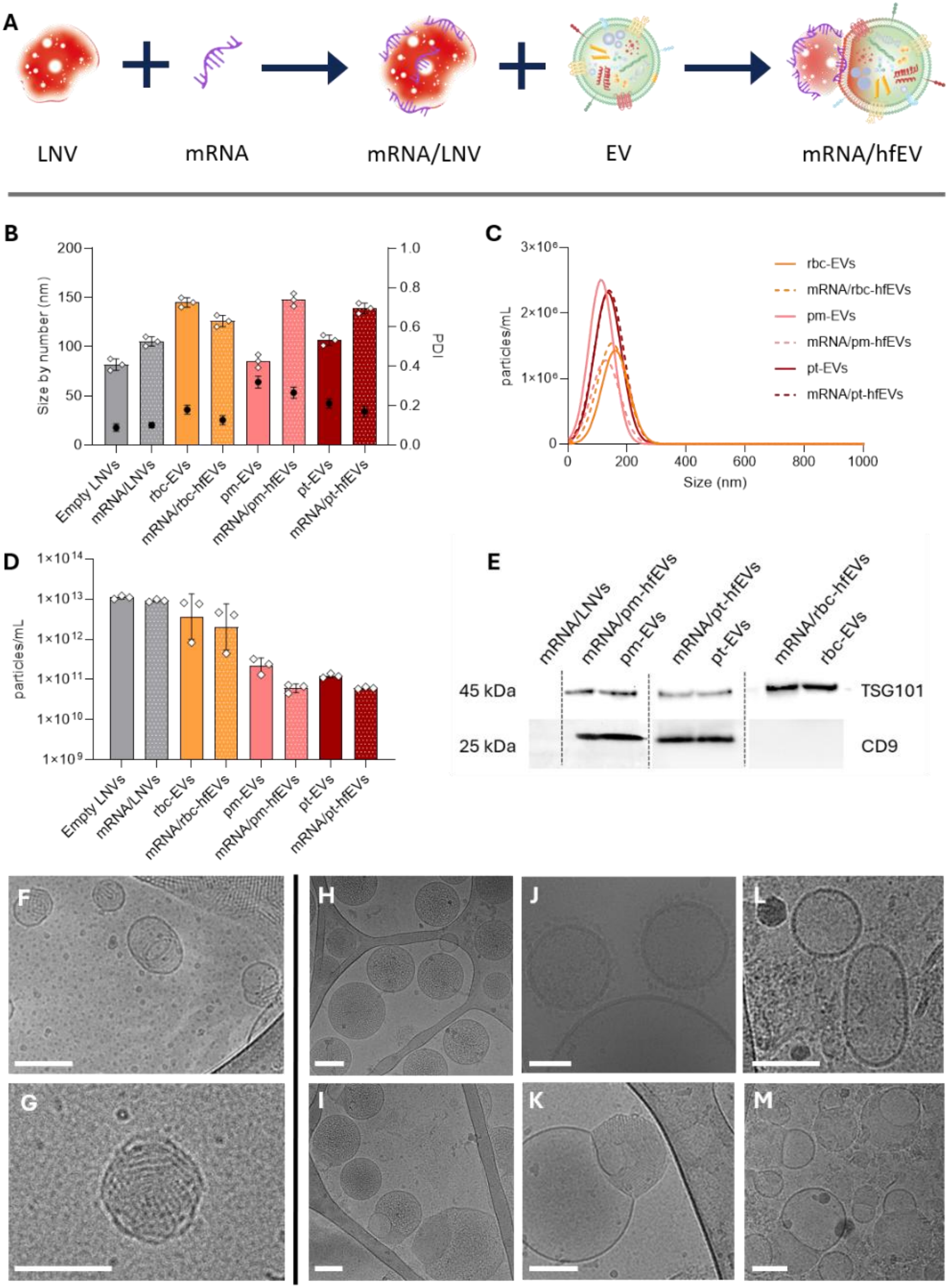
**A**. Schematic representation of the mRNA loading approach into EVs. **B**. Size (bars) and polydispersity index (PDI) (black dots) of empty and mRNA/LNVs, EVs, and mRNA/hfEVs measured by DLS. **C**. Size distribution of LNVs, mRNA/LNVs, EVs, and mRNA/hfEVs measured by NTA and **D**. respective particle concentrations (particles/mL). **E**. Detection of CD9 and TSG101 in EVs and respective mRNA/hfEVs assessed with Western blotting. mRNA/LNVs were used as a negative control. Data are shown as the mean ± s.d. (n = 3) of three independent batches. Representative morphological cryo-TEM micrographs of **F**. LNVs; **G**. mRNA/LNVs; **H**. rbc-EVs; **J**. pm-EVs; **L**. pt-EVs; **I**. mRNA/rbc-hfEVs; **K**. mRNA/pm-hfEVs; **M**. mRNA/pt-hfEVs. Each scale bar corresponds to 100 nm.

**Figure 2.**
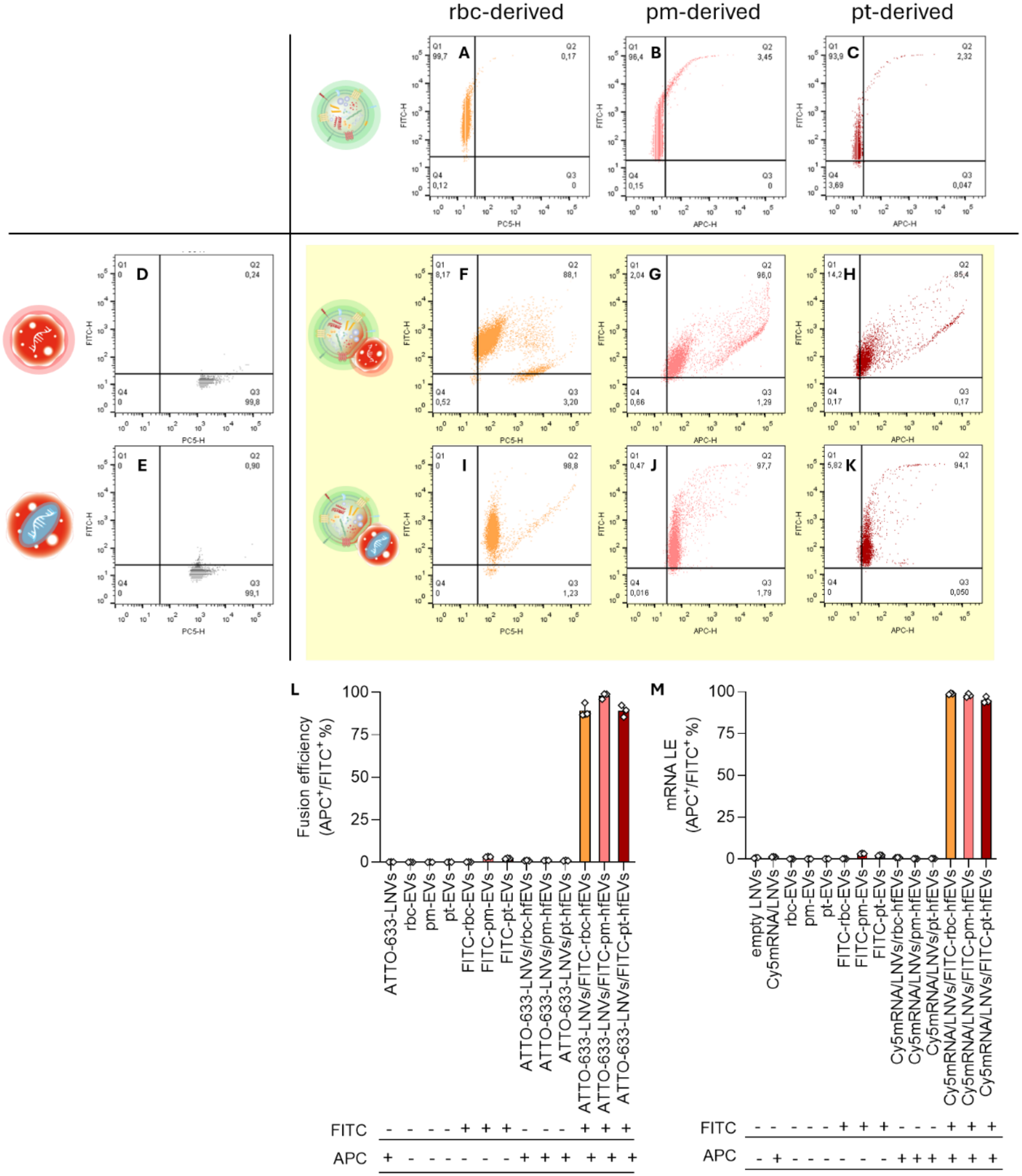
LNV fusion efficiency with rbc-EVs, pm-EVs, and pt-EVs, and subsequent hfEV formation (**F, G, H,** and **L**). mRNA LE% into hfEVs (**I, J, K,** and **M**). LNVs, EVs, and mRNA were labeled with ATTO-633, ExoGlow Green protein, and Cy5, respectively. mRNA/LNVs and EVs were mixed at a particle ratio of 1:1 at 37 °C for 30 minutes. Fluorescent EVs (**A, B,** and **C**), fluorescent LNVs loaded with mRNA (**D**), and LNVs loaded with fluorescent mRNA (**E**) are used as controls. Additional controls are shown in the graphs **L** and **M**. Dot plots of these samples are displayed in Figure 4SI. Data are shown as the mean ± s.d. (n = 3) of three independent batches.

**Figure 3.**
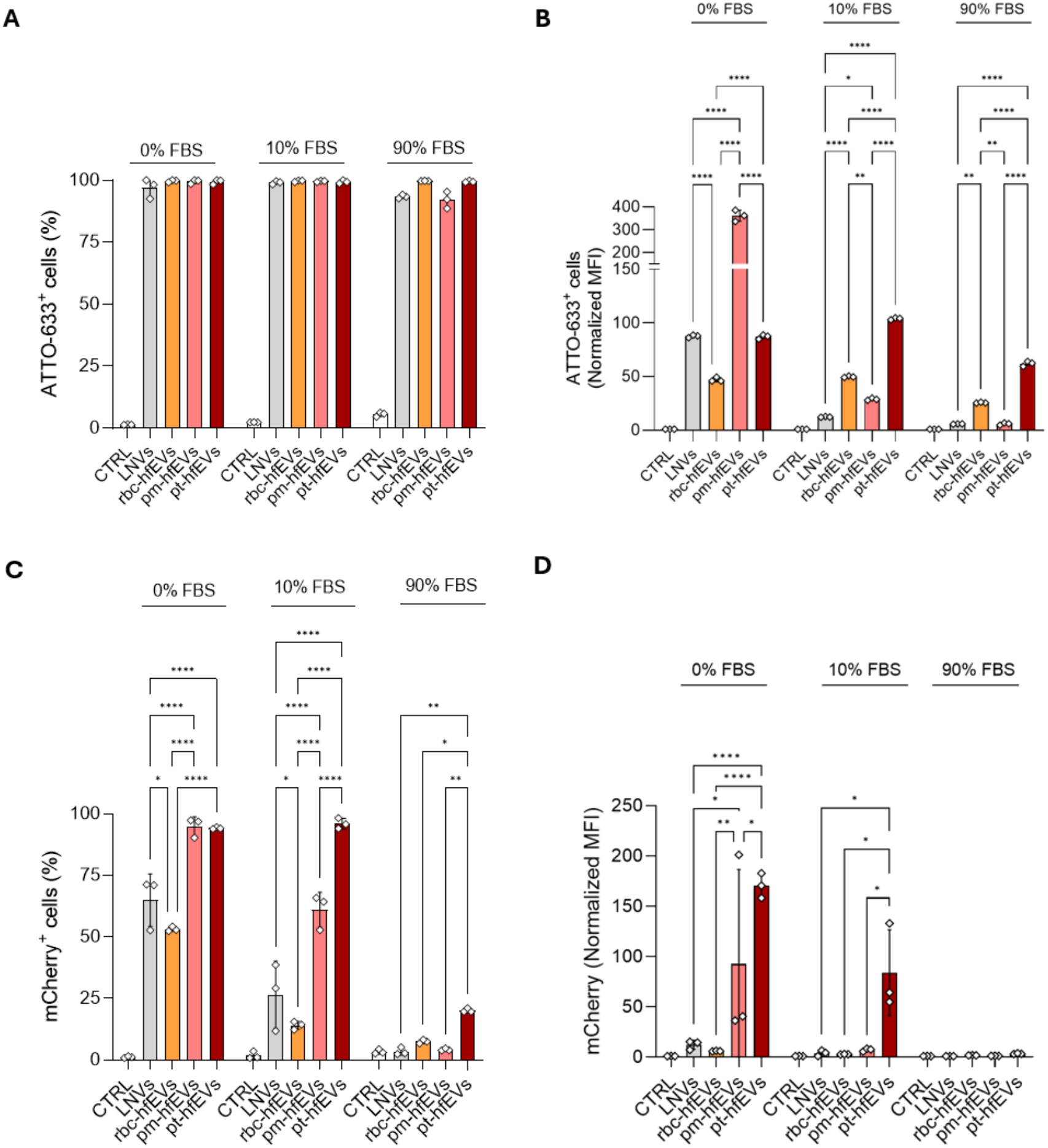
**A** and **B** show uptake of LNVs, rbc-hfEVs, pm-hfEVs, and pt-hfEVs in ARPE-19 cells, measured as positive cell % and mean fluorescent intensity (MFI) after 4 hours, respectively. PBS was used as a negative control. To track the carriers, ATTO-633-DOPE was used in LNVs. **C** and **D** show the transfection efficacy of mCherry mRNA-loaded LNVs, rbc-hfEVs, pm-hfEVs, and pt-hfEVs in ARPE-19 cells, showing the % of positive cells and MFI after 24 hours for mRNA-loaded LNVs/EVs at a 1:1 ratio at 37 °C for 30 minutes. Data are shown as the mean ± SD (*n* = 3) of three independent batches. Statistical tests and data analysis were performed on PRISM 11.0. The following notation conventions were adopted: * p<0.05, ** p<0.01, *** p<0.001, **** p<0.0001.

### LNVs load mRNA into blood-derived EVs to an extent of ∼ 95%

Quantitative analysis of LNVs’ hemi-fusion with EVs and mRNA loading into hfEVs was performed using NanoFCM (**Figure 2**). mRNA/LNVs hemi-fused with rbc-EVs, pm-EVs, and pt-EVs to 90 + 4%, 97 + 2%, and 88 + 4%, respectively (**Figures 2F, 2G, 2H**, and **2L**). Conversely, mRNA loading efficiency in hfEVs were 99 + 1%, 97 + 1%, and 95 + 2%, respectively (**Figures 2I, 2J, 2K**, and **2M**). These results underscored the effectiveness and versatility of our approach, eliminating the need for additional purification steps. Subpopulations were visible with fluorescent LNVs (**Figures 2F, 2G**, and **2H**) but largely disappeared when ATTO-633 fluorescence was replaced with mRNA fluorescence (**Figures 2I, 2J**, and **2K**). This might be due to the use of ATTO-633 in LNVs, which may induce some self- and hetero-aggregation. Additional representative dot plots for all control samples are shown in **Figure 4SI**, confirming mRNA/hfEV formation in all tested formulations.

**Figure 4:**
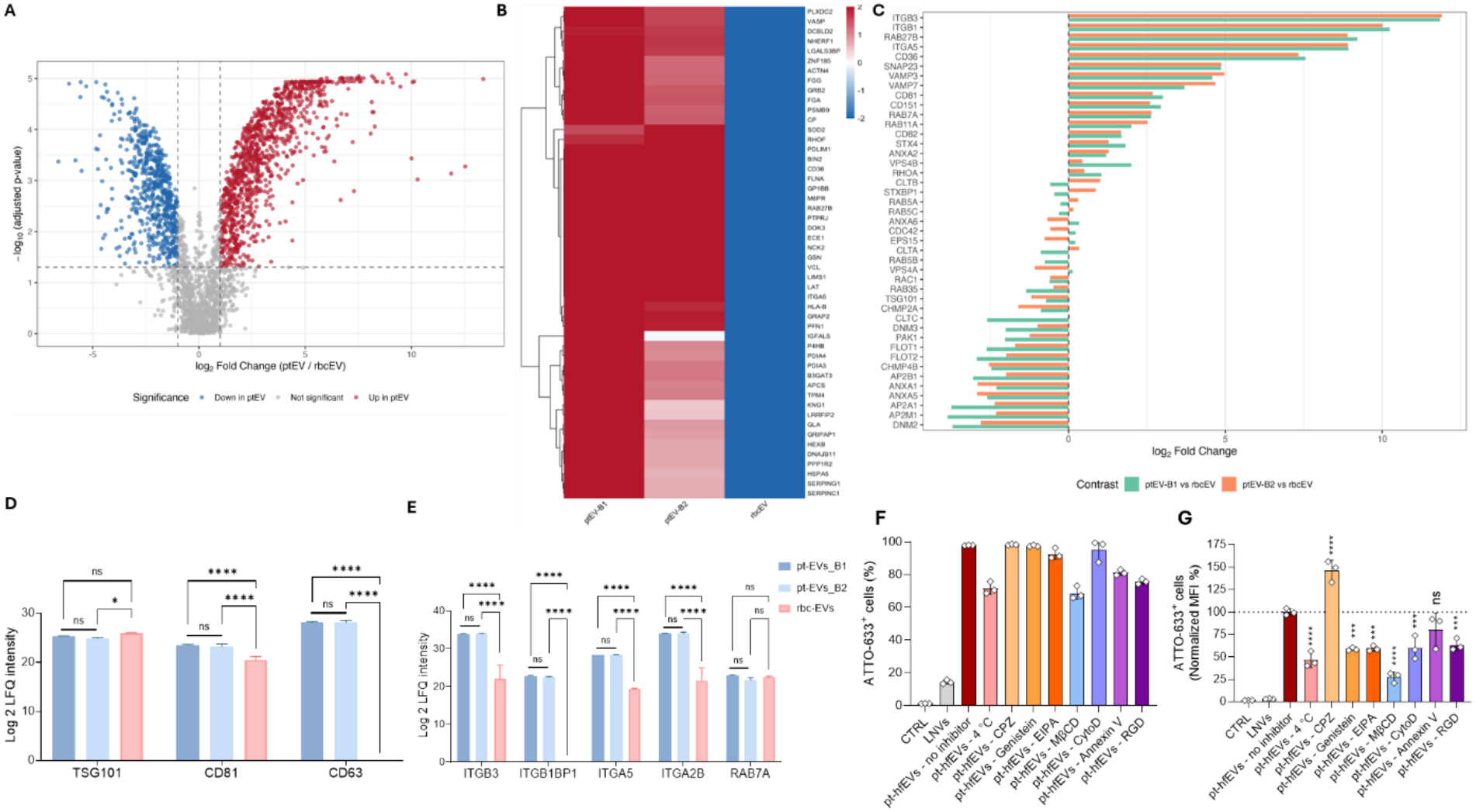
Proteomic profiling of pt-EVs compared to rbc-EVs. **A.** Volcano plot showing the abundance of proteins in the pt-EVs isolated from two independent batches (pt-EV_B1, pt-EV_B2) relative to rbc-EVs. Red dots represent upregulated proteins in pt-EVs, and blue dots represent downregulated proteins. Statistical significance was determined using a moderated t-test with Benjamini–Hochberg correction; proteins with adjusted p < 0.05 and log₂ fold change > 1 were considered significant. Red dots represent proteins upregulated in pt-EVs, while blue dots represent proteins downregulated in pt-EVs relative to rbc-EVs; grey dots denote non-significant features. **B.** Heatmap showing the top 50 differentially abundant proteins enriched in the two pt-EV batches compared to rbc-EVs. Values are row-wise z-scored log₂ intensities. Proteins shown met the significance threshold of adjusted p < 0.05 and log₂FC > 1 (Benjamini–Hochberg). **C.** Bar plot showing the log₂ fold changes of uptake and internalization proteins expressed in the pt-EVs and rbc-EVs. Only proteins with adjusted p < 0.05 (Benjamini–Hochberg) in at least one batch comparison are displayed. Positive log₂FC indicates enrichment in pt-EVs. **D.** Bar plot showing the specific protein abundance for pt-EVs *vs.* rbc-EVs (TSG101, CD81, CD63). Values are log₂ LFQ intensities. Statistical analysis was performed using two-way ANOVA with Dunnett’s multiple-comparison test. **E.** Bar plot showing significant upregulation of integrin-associated proteins (ITGB3, ITGB1BP1, ITGA5, ITGA2B) in pt-EVs *vs.* rbc-EVs. Values are log₂ LFQ intensities. In Figures **D** and **E**, statistical analysis was performed using two-way ANOVA with Dunnett’s multiple-comparison test. **F** and **G**, show the uptake (positive cell % and MFI %, respectively) of LNVs and pt-hfEVs in ARPE-19 cells measured after 1 hour of incubation. ARPE-19 cells were pre-incubated for 30 minutes with inhibitors of different uptake pathways: CPZ (15 µM), genistein (200 µM), EIPA (40 µM), MβCD (5 mM), or Cytochalasin D (5 µM). Incubation at 4 °C was used to inhibit all energy-dependent mechanisms. PBS served as the negative control; ATTO-633-labeled pt-hfEVs served as the positive control, and results were normalized accordingly. Results are expressed as means ± standard deviations of three measurements. Statistical tests & data analysis for Figures **F** and **G** were performed with PRISM 11.0. The following notation were adopted: * p<0.05, ** p<0.01, *** p<0.001, **** p<0.0001

### mRNA/pt-hfEVs successfully transfect ARPE-19 cells

The uptake and transfection efficacy of mCherry mRNA-loaded rbc-hfEVs, pm-hfEVs, and pt-hfEVs were investigated and compared in human retinal pigment epithelium cells (ARPE-19) (**Figure 3**). First, cell viability after treatment with empty LNVs and mRNA/LNVs was assessed (**Figure 5SI**), showing no relevant toxicity. Almost 100% of cells were positive for hfEVs (**Figure 3A**) at all the tested FBS percentages. However, MFI values varied by EV type (**Figure 3B**), with pm-hfEVs showing the highest uptake and rbc-hfEVs the lowest at 0% FBS. However, at 10% and 90% FBS, the pm-hfEV uptake decreased drastically. pt-hfEVs showed significant and stable uptake under all tested conditions. The uptake (**Figures 6ASI** and **6BSI**) and transfection efficacy (**Figures 6CSI** and **6DSI**) of non-fluorescent rbc-EVs, pm-EVs, and pt-EVs are also reported as controls in the SI. mCherry mRNA/pt-hfEVs showed nearly 90% mCherry-positive cells and transfection efficacy up to 10% FBS (**Figures 3C** and **3D**). In contrast, mCherry mRNA/rbc-hfEVs showed no transfection efficacy in ARPE-19 cells, while mCherry mRNA/pm-hfEVs showed large batch-to-batch variability (**Figures 3C** and **3D**). This may be due to heterogeneous EV populations in human plasma, as well as low-density lipoproteins (LDL). These LDL particles are difficult to fully separate from EVs and can interfere with EV counting by NTA, leading to an overestimation of EV numbers. A more detailed study of the presence of LDL in the EV and related hfEV samples is presented in **Figure 7SI**. LNVs showed no transfection efficacy, confirming that EVs specifically enable mRNA delivery and translation into protein. Furthermore, this study showed that different EVs interact differently with retinal pigment epithelium (RPE) cells, suggesting that selecting an appropriate EV is essential for *in vivo* delivery/transfection performance.

**Figure 5.**
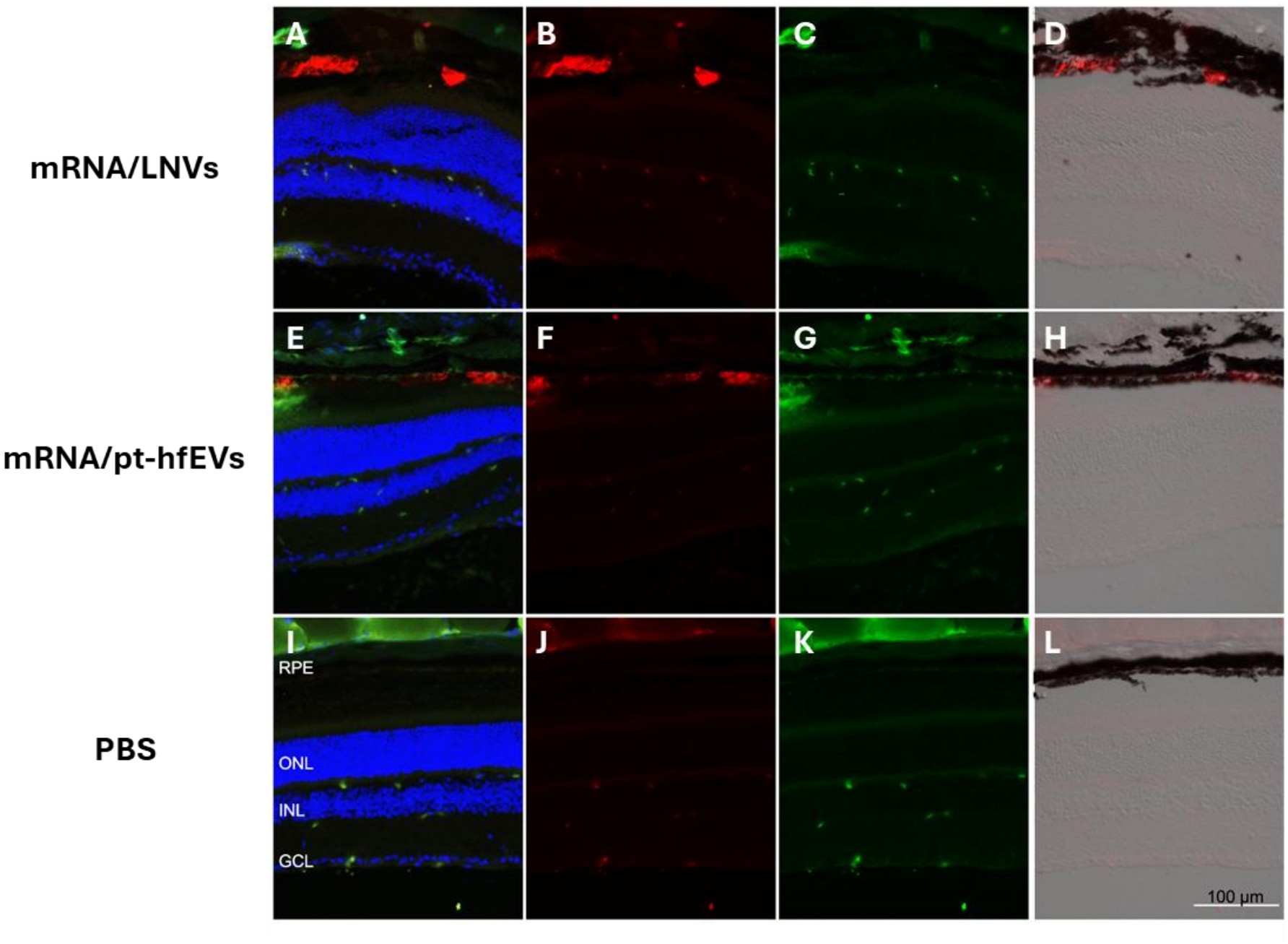
Fluorescent images of the mouse retina following SR injections of mCherry mRNA/LNVs, mCherry mRNA/pt-hfEVs, and PBS. From left to right: merge (**A, E,** and **I**), mCherry (red, **B, F,** and **J**), autofluorescence (green, **C, G,** and **K**), and DIC/mCherry (**D, H,** and **L**). 1 μL of each formulation containing 8 ng mCherry mRNA in 1 × 10^8 particles was injected into each mouse eye (*n* = 4 eyes).

### Integrin and adhesion signaling pathways are selectively enriched in pt-EVs

Because pt-EVs were the best candidate for transfecting retinal cells, and their surface markers could influence pt-EV uptake and internalization, we performed proteomic and lipidomic profiling of pt-EVs isolated from two independent human pooled blood batches and compared them with rbc-EVs, which showed no significant transfection efficacy in ARPE-19 cells. A total of 5,732 protein groups were initially identified across all samples, of which 2,827 were quantified in all three conditions (ptEV-B1, ptEV-B2, and rbcEV) after quality filtering (human, mapped annotation, ≥2 unique peptides, and ≥2 valid quantitative values per group) and were retained for differential abundance analysis. Preliminary quantitative comparison of differential protein abundance between pt-EVs and rbc-EVs revealed a substantial set of altered proteins (**Figure 4A**). To visualize the most discriminatory proteins, we generated a heatmap of the top 50 differentially abundant proteins enriched in the two pt-EV batches compared with rbc-EVs (**Figure 4B**). The two pt-EV batches clustered together and were clearly separated from rbc-EVs. Proteins upregulated in both batches included the canonical EV-specific markers TSG101, CD81, and CD63, whose abundance is shown in **Figure 4D**. Additionally, the heatmap showed upregulation of integrin subunits (ITGB1, ITGB3, ITGA5 and ITGA2B), the scavenger receptor CD36, cytoskeletal and focal-adhesion regulators (FLNA, VCL, ACTN4, PFN1, PTK2, TLN1, LIMS1), vesicle trafficking and SNARE components (RAB27B, VAMP3, SNAP23 and RAB11A). Consistent with this, integrin-associated proteins (ITGB3, ITGB1BP1 and ITGA5) were upregulated in pt-EVs *vs.* rbc-EVs as shown in **Figure 4E**. Next, we examined the log₂ fold changes of proteins annotated to uptake and internalization processes in pt-EVs *vs.* rbc-EVs. Several endocytic, adhesion, and membrane-trafficking proteins showed upregulation in both pt-EV batches relative to rbc-EVs (**Figure 4C**). These proteins were associated with vesicle-mediated transport, endoplasmic reticulum organization, intracellular protein transport, protein-containing complex assembly, vesicle organization, integrin-mediated signaling, regulation of focal adhesion assembly, and the regulation of cell–substrate, cell–matrix, and cell–cell adhesion. To determine which biological processes were over-represented among differentially abundant proteins, we performed STRING Gene Ontology (GO) enrichment analysis on the top 50 significant Biological Process terms (**Figure 8ASI**). Proteins enriched in pt-EVs were associated with protein targeting, vesicle-mediated transport, regulation of cell adhesion, extracellular matrix organization, platelet degranulation, and regulation of proteolysis (STRING database v12.0, GO biological process; Benjamini–Hochberg corrected, FDR < 0.05). To resolve the specific uptake- and internalization-related pathways enriched in pt-EVs, we next examined integrin and adhesion signaling pathways by STRING GO enrichment (**Figure 8BSI**). Enriched pathways included integrin-mediated signaling, regulation of cell–substrate adhesion, extracellular matrix organization, homotypic cell–cell adhesion, leukocyte cell–cell adhesion, and regulation of focal adhesion assembly. Dot size reflected the number of contributing genes, while dot color encoded −log₁₀ FDR, with the strongest enrichment observed for regulation of cell–substrate adhesion and positive regulation of cell–substrate adhesion. Notably, terms related to cell–cell adhesion, cell–substrate adhesion, and integrin-mediated signaling were among the most enriched, consistent with the platelet origin and adhesive properties of pt-EVs. These findings indicate that pt-EVs are enriched in proteins that govern integrin-dependent adhesion and matrix interactions, which may underlie their enhanced targeting and internalization capacity compared with rbc-EVs.

To validate the role of the integrin-mediated pathway in pt-EV uptake, we investigated the uptake mechanism in ARPE-19 cells. Prior to this investigation, we assessed cell viability after treatment with inhibitors of different uptake pathways. At the tested concentration, none of the reagents showed high cytotoxicity, but at higher concentrations, CPZ and EIPA displayed the greatest toxic effect on cells (**Figure 9SI**). The uptake of ATTO-633-labeled pt-hfEVs by ARPE-19 cells was quantified by flow cytometry using two complementary metrics: the percentage of ATTO-633⁺ cells (**Figure 4F**), reflecting the frequency of cell–EV association, and normalized MFI (**Figure 4G**), which indicates the amount of EV-associated signal per cell. ATTO-633-labeled LNV control showed minimal signal in both metrics, confirming that pt-hfEV uptake is driven mostly by pt-EVs. Under standard conditions (37 °C, no inhibitor), nearly all cells were ATTO-633⁺ (∼ 98%), with MFI set to 100% as a reference. Incubation at 4 °C, which arrests energy-dependent endocytosis, reduced both metrics (∼ 72% positive cells; ∼ 46% MFI), consistent with active, energy-requiring internalization contributing substantially to pt-hfEV uptake (77). This aligns with the general model that EVs enter recipient cells predominantly through energy-dependent endocytic mechanisms rather than passive membrane fusion, including clathrin-dependent and clathrin-independent routes such as caveolin-mediated uptake, macropinocytosis, phagocytosis, and lipid raft-mediated internalization. Further, our results suggest that the EV population likely enters cells *via* more than one route (78). MβCD produced the strongest reduction in MFI (∼27% of control, ∼73% decrease), while genistein, EIPA, and cytochalasin D each produced a comparable, intermediate reduction (∼58–60% of control), and none of these four inhibitors reduced the percentage of positive cells as substantially as they reduced MFI. This pattern - a dominant cholesterol/raft-dependent contribution alongside partial, non-exclusive contributions from actin-, kinase-, and Na⁺/H⁺-exchanger-dependent processes - mirrors the mechanistic profile reported for EV uptake generally, where cholesterol and tyrosine kinase activity (clathrin-independent endocytosis) and Na⁺/H⁺ exchange and PI3K activity (macropinocytosis) were each shown to be required (79). CPZ did not reduce MFI but significantly increased it (∼ 146% of control), while leaving the percentage of positive cells essentially unchanged from the no-inhibitor condition. A directly comparable finding has been reported for EV uptake in HeLa cells, where CPZ likewise failed to inhibit (and instead modestly enhanced) uptake, an effect attributed to compensatory activation of alternative endocytic pathways when clathrin-mediated endocytosis is pharmacologically suppressed, a phenomenon termed cross-regulation (79,80).

Similar to proteomic analysis, heatmap analysis of the top 50 differentially abundant lipid features across pt-EV-B1, pt-EV-B2 and rbc-EVs revealed clear batch-consistent separation between pt-EVs and rbc-EVs (**Figure 10SI)**. These lipids met the significance threshold of adjusted p < 0.05 (Benjamini–Hochberg) and |log₂FC| > 1, with values displayed as row-wise z-scored log₂ intensities. The lipids consistently upregulated in both pt-EV batches relative to rbc-EVs were dominated by three groups: hexosylceramides (Hex3Cer and Hex2Cer species), ether-linked phosphatidylethanolamines (PE O- species), and triglycerides (TG species). Representative features included Hex3Cer 18:1;2O/24:0, Hex3Cer 18:1;2O/22:0, Hex2Cer 18:1;2O/22:0, PE O-38:5, PE O-40:5, PE O-38:7, TG 50:3, TG 56:6 and TG 58:8, all of which showed positive z-scores in both pt-EV batches and negative z-scores in rbc-EVs. To determine which lipid classes drive the separation between pt-EVs and rbc-EVs, we computed the log₂ odds ratio of enrichment for each lipid class (**Figure 10SI**). Classes with log₂ odds ratio > 0 were enriched in pt-EVs, whereas classes with log₂ odds ratio < 0 were depleted. Phosphatidylethanolamine (PE), sphingomyelin (SM), phosphatidylserine (PS) and ceramide/hexosylceramide (Cer/HexCer) were enriched in pt-EVs (adjusted p < 0.05, Benjamini–Hochberg), whereas lysophosphatidylcholine (LPC), lysophosphatidylethanolamine (LPE), phosphatidylcholine (PC) and phosphatidylinositol (PI) were depleted in pt-EVs relative to rbc-EVs. Dot size encoded the number of significant features per lipid class, and dot color encoded −log₁₀ adjusted p, with the strongest enrichment observed for PE (PE O-34:1) and SM (SM 34:1;O2). Taken together, these preliminary analyses demonstrate that pt-EVs are enriched in integrin- and adhesion-related proteins and in PS-, PE-, and SM-lipid classes, while rbc-EVs are comparatively depleted of these features.

### *In vivo* proof-of-concept: mRNA/pt-hfEVs transfect RPE and Müller glia cells in mice after intraocular administration

Because pt-hfEVs showed the greatest transfection efficacy and reproducibility *in vitro* and display a suitable proteomic and lipidomic profile, we selected them for further *in vivo* testing in mice. mCherry mRNA/pt-hfEVs, as well as mCherry mRNA/LNVs, were injected subretinally (SR) (**Figure 5**) and intravitreally (IV) (**Figure 6**) into mouse eyes. PBS-injected eyes served as a negative control. After SR delivery of either LNVs or pt-hfEVs, immunofluorescence detected mCherry protein exclusively in the retinal pigment epithelium (RPE) (**Figures 5A-5H**) compared to PBS-injected control eyes (**Figures 5I-5L**). Although mCherry fluorescence was detected in all injected eyes, the efficacy was low, and only a few cells appeared transduced. Nevertheless, the data clearly demonstrate that pt-hfEVs can deliver mRNA to target cells, leading to production of the protein encoded by the delivered mRNA. pt-hfEVs did not show a significant advantage over LNVs when administered subretinally (**Figures 5B** and **5F**), suggesting that LNVs alone may transfect RPE cells upon *in situ* injection. All injected substances were generally well tolerated, as morphological disturbances were detected primarily at the injection site (**Figure 11SI**). Furthermore, IBA1 immunostaining revealed comparable microglial status in the transduced areas of both LNV- and pt-hfEV-injected eyes compared with PBS-injected control eyes after SR injections (**Figure 12SI**). Intravitreal administration of LNVs did not elicit mCherry protein expression in any of the tested eyes (**Figure 6A-6D**). Interestingly, in one of the four pt-hfEVs IV-injected eyes, not only RPE but also Müller glia cells (MG) displayed mCherry immunoreactivity (**Figure 6E-6L**). The detected red signal was consistent with mCherry expression, and no corresponding fluorescence was detected in the green autofluorescence channel (**Figures 6F** and **6J** *vs.* **6G** and **6K**). Consistent with observations in SR PBS-injected eyes, we detected no specific fluorescent signal in IV PBS-injected eyes (**Figures 6M-6P**). We speculate that MG cells, the only cells spanning the full thickness of the retina, may facilitate transport of mRNA/pt-hfEVs from the vitreous to the RPE by acting as a transretinal channel across the layers. After internalization of mRNA/pt-hfEVs, MG and RPE cells selectively express the mCherry protein. However, the injected mRNA dose was low (8 ng), and additional studies are necessary to increase its concentration in the formulation. The low mRNA concentration is mainly due to the limited EV concentration, as mRNA/LNVs must be diluted almost 100 times to achieve 1:1 particle interaction with EVs. On the other hand, increasing mRNA copies per LNV appears to compromise LNV hemi-fusion with EVs and the intracellular pathway (data not shown). For further studies, the formulation must be improved to validate transfection efficacy in RPE and MG cells in mice and to conduct a dose-escalation and toxicity investigation. Similar to the situation after SR injections, IV injection of pt-hfEVs did not cause a major activation of microglial cells, even though a few microglia appeared slightly more amoeboid than in PBS-injected controls **(Figure 13SI**).

**Figure 6.**
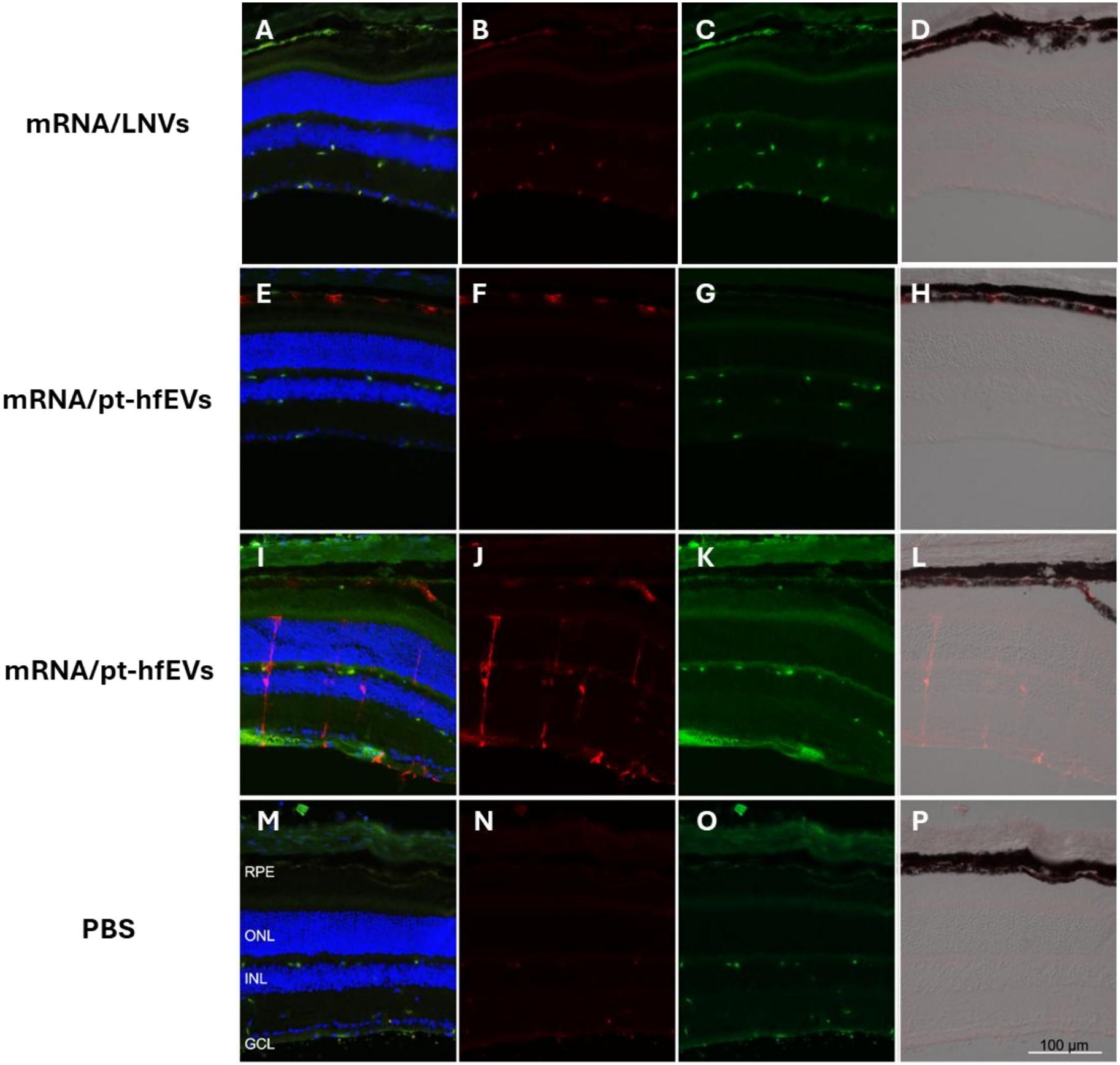
Fluorescent images of the mouse retina following IV injections of mCherry mRNA/LNVs, mCherry mRNA/pt-hfEVs, and PBS. From left to right: merge (**A, E, I,** and **M**), mCherry (red, **B, F, J,** and **N**), autofluorescence (green, **C, G, K,** and **O**), and DIC/mCherry (**D, H, L,** and **P**). 1 μL of each formulation containing 8 ng mCherry mRNA in 1 × 10^8 particles was injected into each mouse eye (*n* = 4 eyes).

The enhanced efficacy of pt-hfEVs to transduce RPE cells *in vitro*, compared with rbc- and pm-hfEV formulations, likely stems from differences in uptake and intracellular trafficking. Preliminary proteomics analysis showed upregulation of the canonical EV-specific markers TSG101, CD81, and CD63 proteins in the pt-EVs (81). Further, pt-EVs showed enrichment in ITGB1P1, ITGB3, ITGA2B, and ITGA5, integrin subunits that play a critical role in EV binding, capture, and endocytic internalization into recipient cells (81,82). In addition, pt-EVs were enriched in Rab GTPases RAB5A and RAB7A, which are master regulators of endosomal trafficking and EV uptake and have been described as core endocytic regulators (81,83). These findings suggest the reason why pt-hfEVs may have enhanced targeting and internalization capacity relative to rbc-hfEVs in RPE cells. Further lipidomic analysis demonstrated the enrichment of phosphatidylserine (PS), phosphatidylethanolamine (PE), sphingomyelin (SM), ceramide/hexosylceramide (Cer/HexCer), and phosphatidylethanolamine PE in both batches of pt-EVs. It has been reported that PS serves as a recognition signal for recipient cells, and its uptake is mediated through bridging proteins such as MFGE8 and receptors on phagocytes, which facilitate internalization into target cells (84). More recently, PE has been identified as a phagocytic ligand that engages CD300 family receptors (CD300a/CD300b) on macrophages, activating ITAM-containing adaptors and Syk to promote binding and uptake of PE-exposing vesicles (85). Sphingomyelin and ceramide are primarily linked to EV biogenesis; CERT-mediated transport of ceramide to multivesicular endosomes regulates EV formation and sphingolipid composition (86). Thus, the enrichment of PS, PE, SM, and Cer/HerCer in ptEVs may reflect a dual advantage: these lipids support both the structural integrity and biogenesis of pt-EVs and, for PS and PE specifically, may enhance recognition and internalization of pt-hfEVs in RPE cells. Further analysis is required to confirm these preliminary findings.

### Conclusions

We developed a potential alternative carrier to AAVs and LNPs to deliver mRNA to the retina. This carrier is based on hybrid EVs isolated from human platelets (pt-hfEVs). In our proof-of-concept study, we showed that pt-hfEVs selectively transduce RPE and, to a lesser extent, MG cells after IV administration in healthy mice. Because this approach does not require SR injections, which can cause retinal detachment, it could open new ways to safely treat several genetic retinal disorders that are currently untreatable. pt-hfEVs appear to interact with RPE cells *via* specific integrins and adhesion signaling pathways, but further studies are necessary to validate their exact entry mechanism and intracellular trafficking in RPE cells.

Last but not least, this work elucidated a highly efficient and versatile strategy for loading mRNAs into blood EVs. This approach yields mRNA LE greater than 90% and may not require additional purification steps. However, this approach fails for EVs that are too dilute (< 10^9 particles/mL) or insufficiently purified. Each LNV hemi-fuses with one EV, yielding well-structured carriers that retain EV functional capabilities. This approach can ideally be applied to all natural EVs, enabling their investigation as gene-therapy carriers across a wide range of medical applications.

## Supporting Information

mRNA loading efficiency tested by RiboGreen assay, size data measured by DLS, additional cryo-TEM micrographs, additional NanoFCM dot plots of control samples, cell viability assay, uptake and transfection capabilities in retinal cells of control samples, supplementary Western Blotting data, additional proteomics data, cell viability of ARPE-19 cells treated with different types of inhibitors, additional lipidomic analysis, images of the retinal morphology, and IBA1 immunostaining of injected mouse eyes are presented in the Supporting Information document.

## Acknowledgements

Financial support from Venture Kick, and Innosuisse–Swiss Innovation Agency (Application Number: 76252.1 INNO-LS and 131.517 IP-LS) is acknowledged. Stephan Handschin and Miroslav Peterek (ScopeM, Department of Health Sciences and Technology, ETH Zürich, Switzerland) are acknowledged for the cryo-EM images. MT acknowledges the financial support of the CRC-T1 in nanomedicine, regenerative medicine, and Medicament Québec. Antonia Fottner and Marylin Harinquet (University of Zürich, Lab of Retinal Cell Biology) are also acknowledged for their support of the *in vitro* and *in vivo* studies, respectively. Finally, thanks to the Functional Genomics Center Zürich (University of Zürich) for the proteomics and lipidomic analysis.

## Conflict of Interest

The authors declare no conflict of interest.

## Notes

### Competing Interest Statement

The authors have declared no competing interest.

