## Supplementary material for "Hemi-fused blood-derived extracellular vesicles to deliver mRNA to the retina"

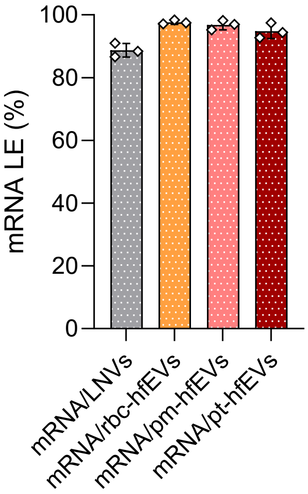


**Figure 1SI**. mCherry mRNA LE% in LNVs and hfEVs assessed with the RiboGreen assay. Data are shown as the mean ± s.d. (n = 3) of three independent batches.

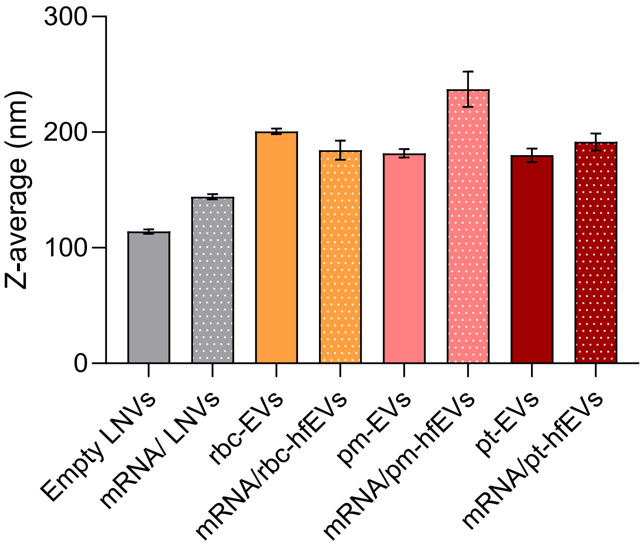


**Figure 2SI**. Size (nm) of empty LNVs, mRNA/LNVs, EVs, and corresponding mRNA/hfEVs, reported as the Z-average. Formulations were analyzed with DLS, and data are shown as the mean ± s.d. ($n$ = 3) of three independent batches.

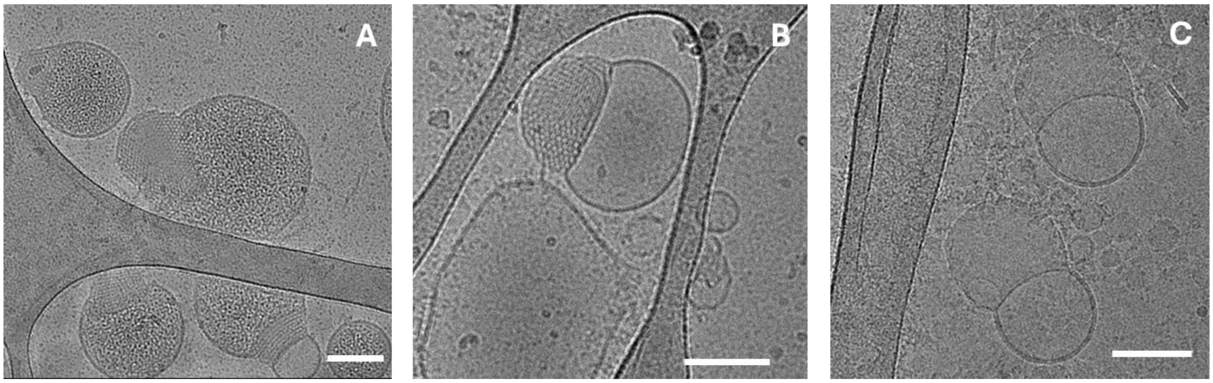


**Figure 3SI**. Additional representative morphological cryo-TEM micrographs of **A**. mRNA/rbc-hfEVs; **B**. mRNA/pm-hfEVs; **C**. mRNA/pt-hfEVs. mRNA/LNVs and EVs were mixed at neutral pH at a particle ratio of 1:1 at 37 ˚C for 30 minutes. Each scale bar corresponds to 100 nm.

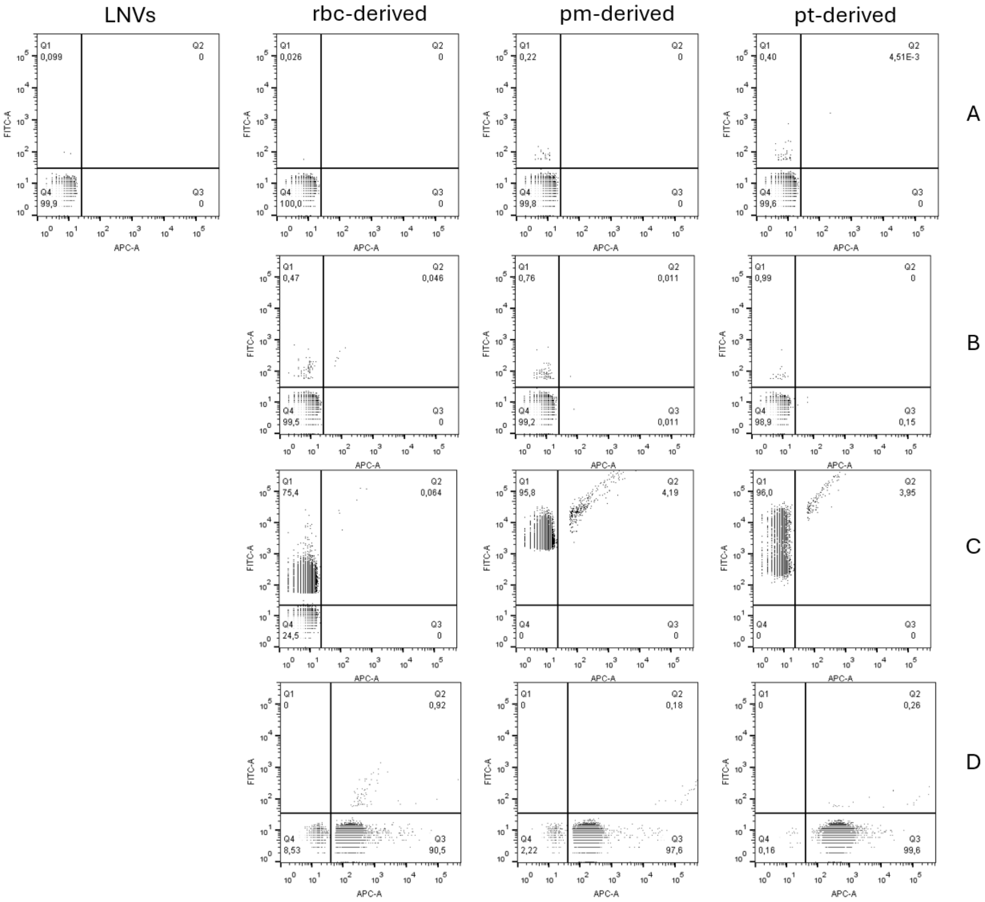


**Figure 4SI.** Most representative dot plots of control samples related to the LNV fusion efficiency with EVs and mRNA loading into hfEVs recorded with NanoFCM. The figure shows **A**. unlabeled LNVs, rbc-EVs, pm-EVs and pt-EVs; **B**. the fusion of unlabeled rbc-EVs, pm-EVs and pt-EVs with unlabeled LNVs, loaded with unstained mRNA; **C**. the fusion of green-labeled rbc-EVs, pm-EVs and pt-EVs with unlabeled LNVs containing unstained mRNA; **D**. the fusion of unlabeled rbc-EVs, pm-EVs and pt-EVs with unlabeled LNVs containing red-labeled mRNA. (n = 3).

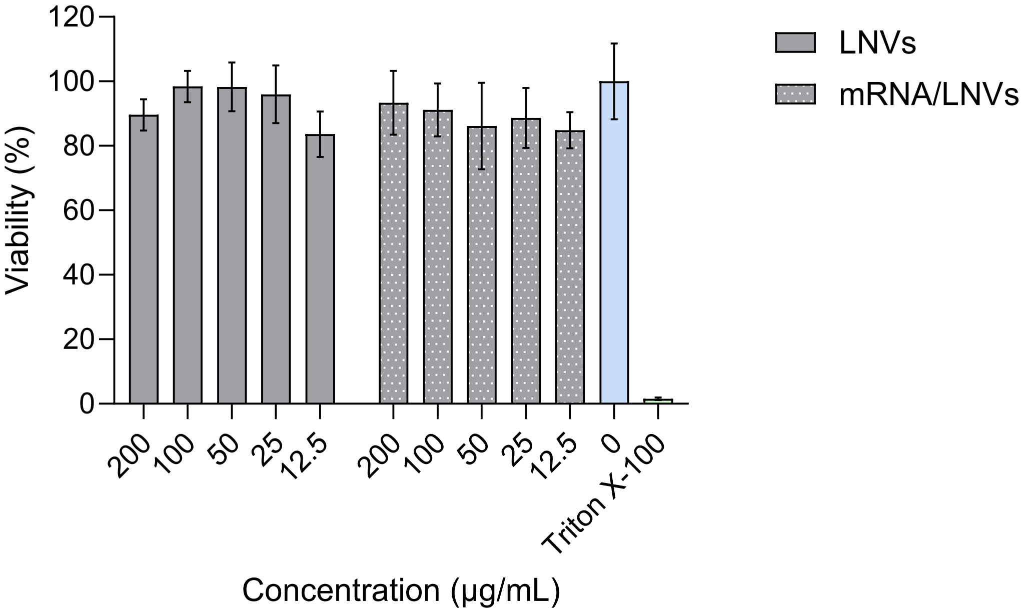


**Figure 5SI**. Cell viability of ARPE-19 cells treated with LNVs and mRNA/LNVs for 24 hours. Cells were treated with LNVs at concentrations ranging from 12.5 to 200 µg/mL. ARPE-19 cells treated with PBS and Triton X-100 serve as negative and positive controls, respectively. Data are shown as the mean ± s.d. ($n$ = 3) of three independent batches.

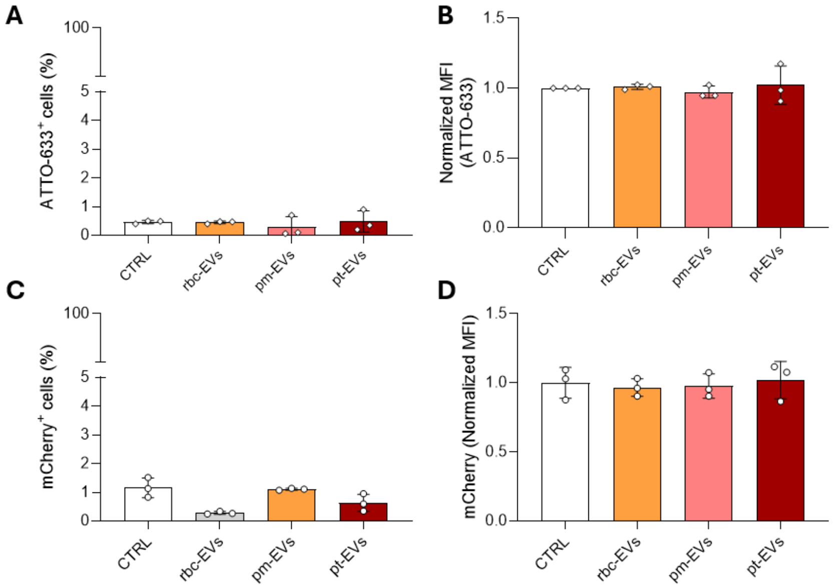

**Figure 6SI**. **A.** and **B.** show the uptake (positive cell % and MFI, respectively) of non-fluorescent rbc-EVs, pm-EVs, and pt-EVs in ARPE-19 cells measured after 4 hours at 10% FBS. PBS was used as a negative control. **C.** and **D.** show the transfection efficacy (positive cell % and MFI) of rbc-EVs, pm-EVs, and pt-EVs in ARPE-19 cells after 24 hours. Data are shown as the mean ± s.d. (n = 3) of three independent batches.

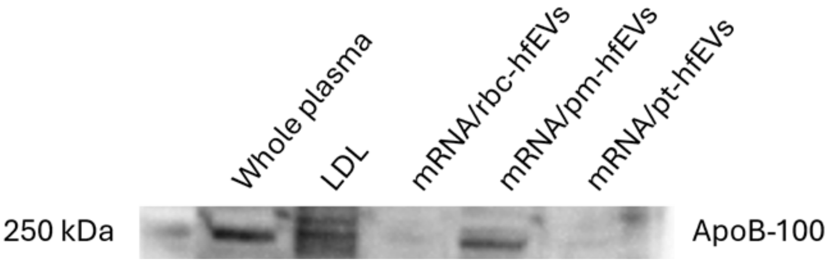


**Figure 7SI.** Detection of LDL in rbc-EVs, pm-EVs, and pt-EVs assessed with Western blotting. The LDL sample was used as a positive control. ApoB-100 was detected using the appropriate antibody (ProteinTech, provided by Thermo Fisher Scientific Inc., Catalog # 20578-1-AP).

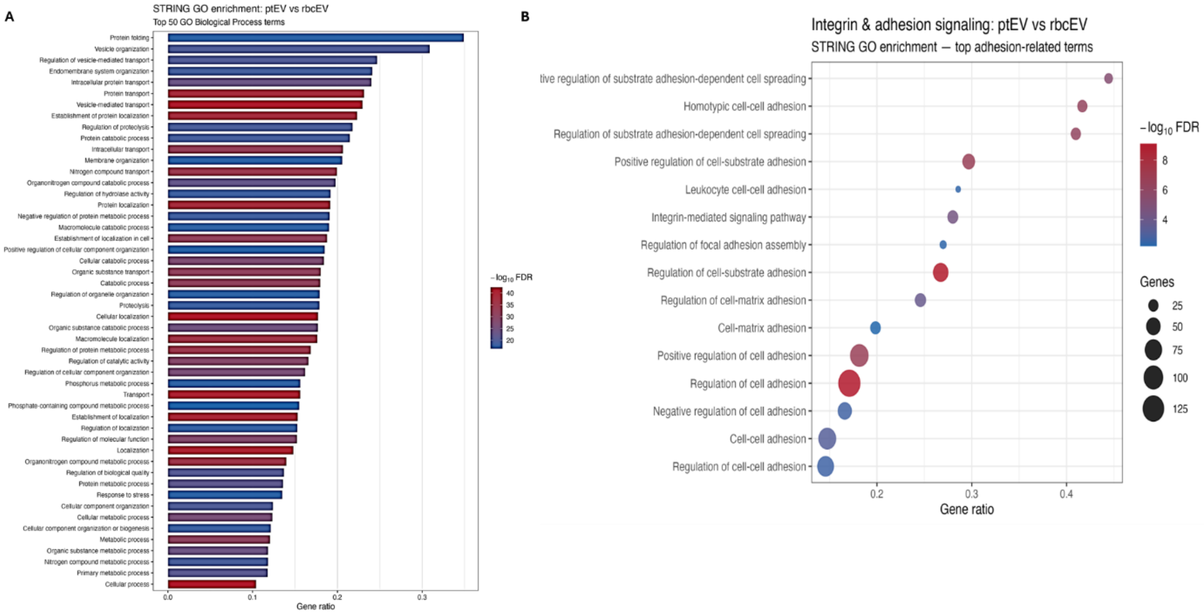

**Figure 8SI:** Proteomics analysis of pt-EVs *vs.* rbc-EVs. pt-EVs isolated from two independent batches of human pooled blood and one batch of EVs isolated from human red blood cells (rbc-EVs) have been collected and processed for lipidomics followed by proteomic analysis at the Functional Genomics Center Zürich, Zürich University, Switzerland. **A.** STRING GO enrichment analysis for the top 50 significantly enriched biological process terms for differentially abundant proteins in pt-EVs *vs.* rbc-EVs (differentially abundant protein gene ratio or fold change). Bar length represents the gene ratio; bar color indicates $-\log_{10}$ FDR (Benjamini–Hochberg corrected, computed by STRING). Only terms with FDR < 0.05 are shown. Enriched terms include protein targeting, vesicle-mediated transport, regulation of cell adhesion, and extracellular matrix organization. **B**. Dot plot showing enrichment of integrin- and adhesion-related signaling pathways in pt-EVs versus rbc-EVs (STRING GO enrichment). Dot size represents the number of genes contributing to each term; dot color indicates $-\log_{10}$ FDR (Benjamini–Hochberg corrected by STRING). Only pathways with FDR < 0.05 are displayed. Key terms include integrin-mediated signaling, regulation of cell–substrate adhesion, and extracellular matrix organization.

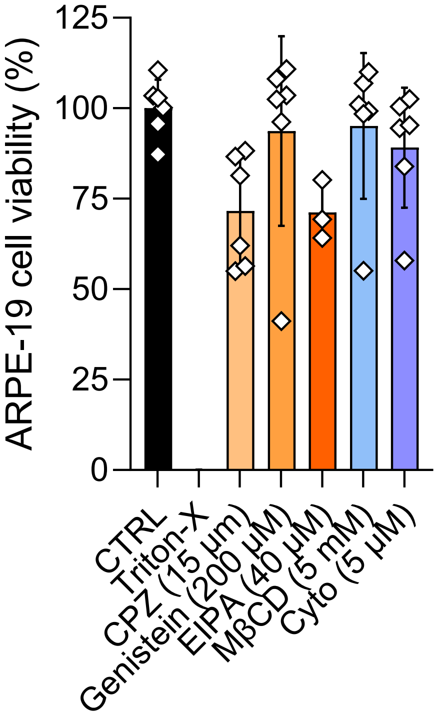

**Figure 9SI.** Cell viability of ARPE-19 cells treated with different inhibitors of uptake pathways after 1.5 hours. Cells were treated with CPZ (15 µM ), genistein (200 µM), EIPA (40 µM), MβCD (5 mM), or Cytochalasin D (5 µM). ARPE-19 cells treated with PBS and Triton X-100 serve as negative and positive controls, respectively. Data are shown as the mean ± s.d.

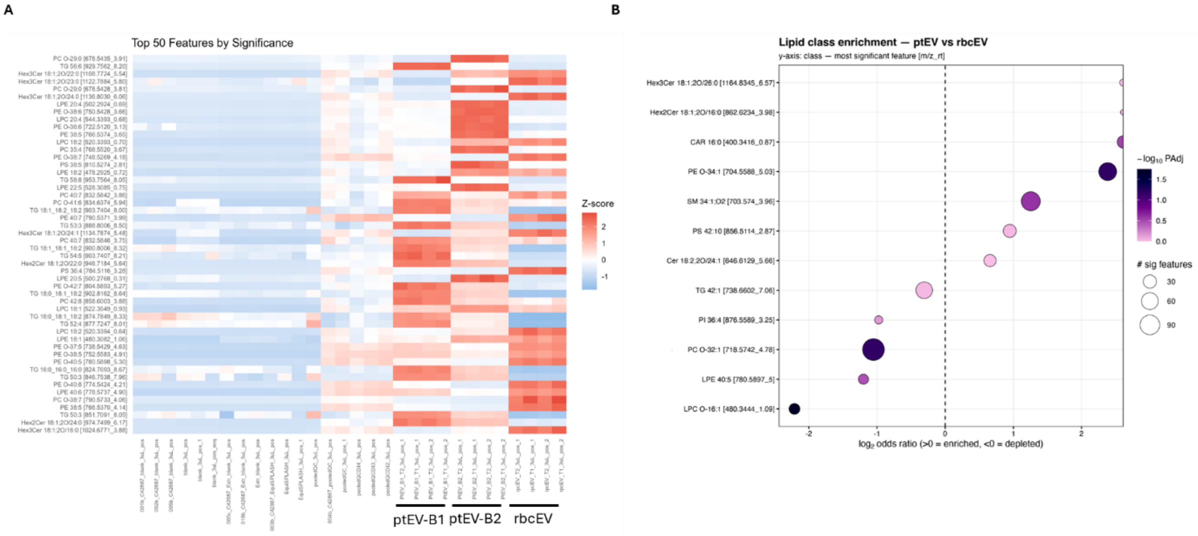


**Figure 10SI.** Lipidomic analysis of pt-EVs *vs.* rbc-EVs. **A.** Heatmap of the top 50 differentially abundant lipid features in pt-EVs (two independent batches, ptEV_B1 and ptEV_B2) compared with rbc-EVs. Values are row-wise z-scored $\log_2$ intensities. Lipids shown met the significance threshold of adjusted $p < 0.05$ (Benjamini–Hochberg) and $|\log_2 FC| > 1$. **D.** Dot plot of lipid class enrichment in pt-EVs *vs.* rbc-EVs. The x-axis shows the $\log_2$ odds ratio (>0 = enriched in pt-EVs; <0 = depleted in pt-EVs); the y-axis lists the most significant feature per lipid class. Dot size represents the number of significant features per class; dot color indicates $-\log_{10}$ adjusted p (Benjamini–Hochberg corrected). Classes enriched in pt-EVs include PE, SM, PS and CAR; classes depleted in pt-EVs include LPC, LPE, PC and PI. Only features with adjusted $p < 0.05$ are shown.

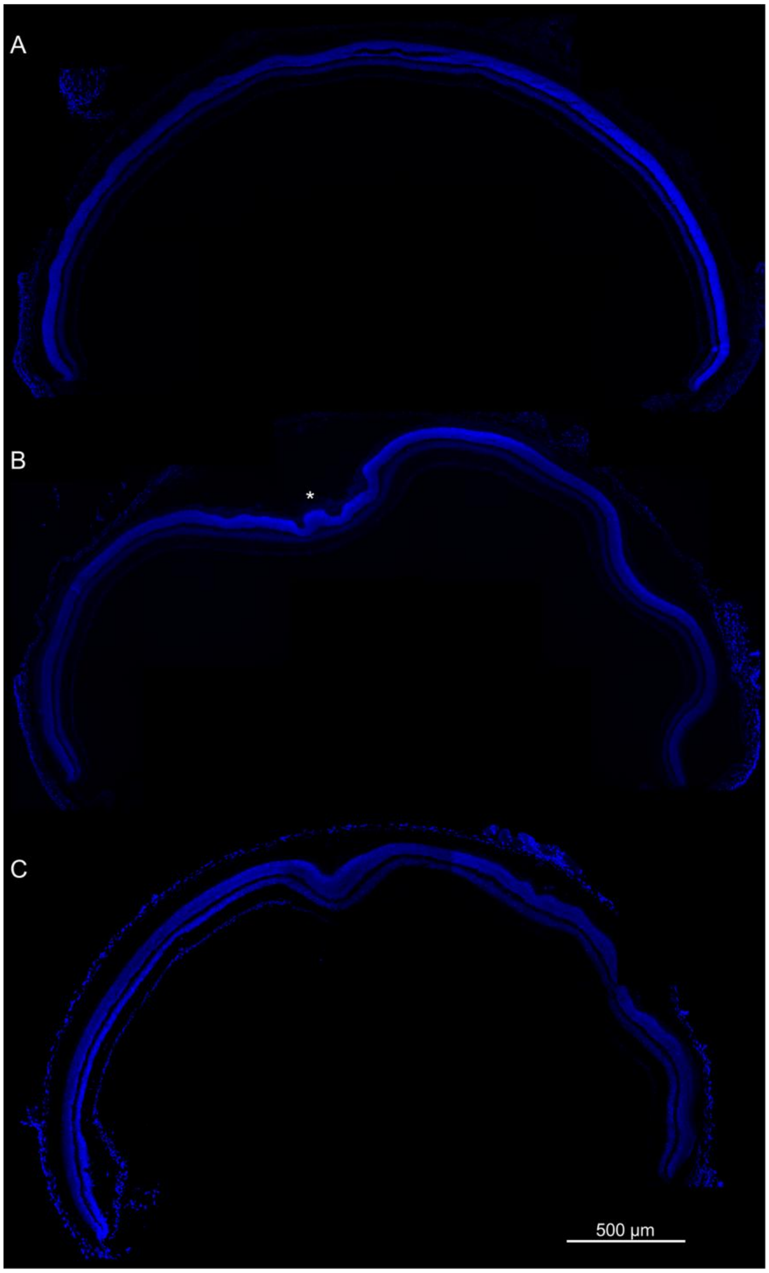


**Figure 11SI.** Fluorescence microscopy of retinal sections 5 days after SR injection of **A.** mRNA/LNVs, **B**. mRNA/pt-hfEVs and **C**. PBS. A 1 µl volume was injected into each eye in all groups. Vesicles were administered at 1 × 10^11 particles/mL containing 8 µg/mL mCherry mRNA. Shown are representative reconstructed retinal panorama images of DAPI-stained retinal nuclear layers ($n = 4$ eyes per group). * denotes the region adjacent to the injection site. Scale bar: 500 µm.

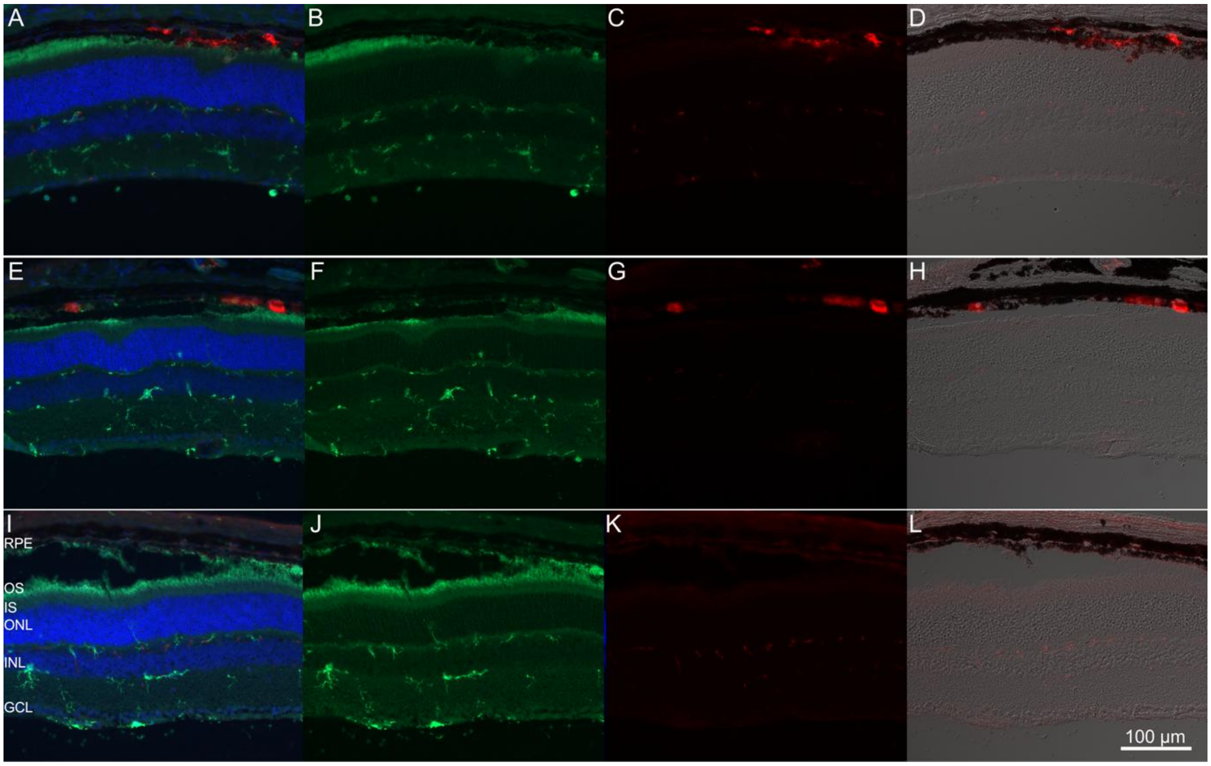


**Figure 12SI.** Fluorescence microscopy of retinal sections 5 days after SR injection of mCherry mRNA/LNVs (**A-D**), mCherry mRNA/pt-hfEVs (**E-H**) and PBS (**I-L**). Columns (left to right) show merged immunofluorescence images (**A, E,** and **I**), IBA1 staining (green; **B, F,** and **J**), mCherry staining (red; **C, G,** and **K**), or DIC/mCherry overlays (**D, H,** and **L**). Nuclei were counterstained with DAPI (blue). A volume of 1 µl was injected into each eye in all groups, with vesicles administered at concentrations of 1 × 10^11 particles/mL containing 8 µg/mL mCherry mRNA. n = 4 eyes per group. RPE, retinal pigment epithelium; OS, outer segments; IS, inner segments; ONL, outer nuclear layer; INL, inner nuclear layer; GCL, ganglion cell layer. Scale bar: 100 µm.

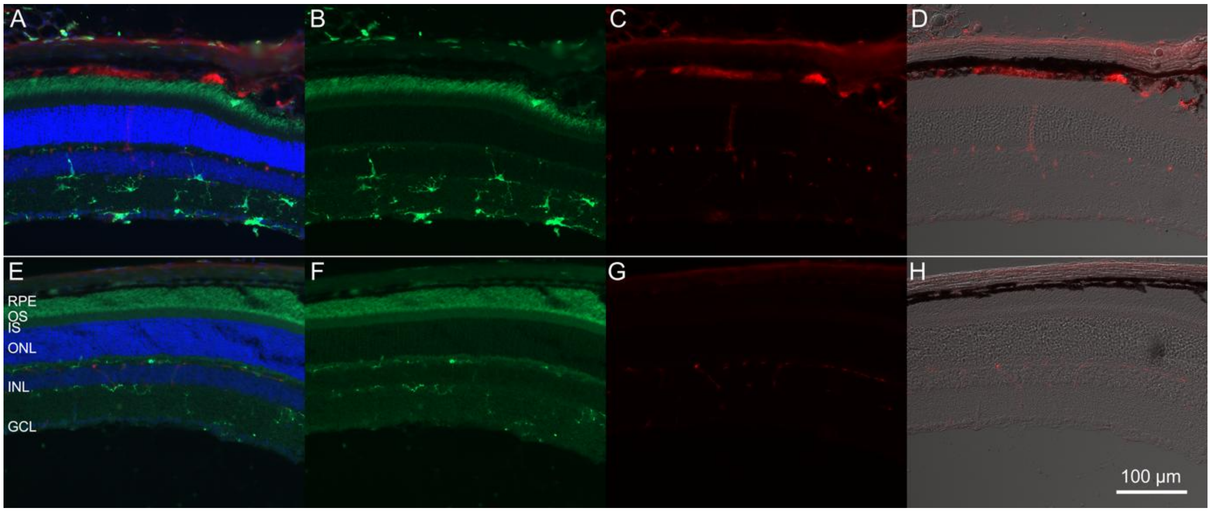


**Figure 13SI.** Fluorescence microscopy of retinal sections 5 days after IV injection of mCherry mRNA/pt-hfEVs (**A-D**) or PBS (**E-H**). Columns (left to right) represent merged immunofluorescence images (**A, E**), IBA1 staining (green, **B**, **F**), mCherry staining (red, **C, G**) or DIC/mCherry overlays (**D, H**). Nuclei were counterstained with DAPI (blue). A volume of 1 µl was injected into each eye in all groups, with vesicles administered at concentrations of $1 \times 10^{11}$ particles/mL containing 8 µg/mL mCherry mRNA. n = 4 eyes per group. RPE, retinal pigment epithelium; OS, outer segments; IS, inner segments; ONL, outer nuclear layer; INL, inner nuclear layer; GCL, ganglion cell layer. Scale bar: 100 µm.
